# Nuclear mechanotransduction regulates neuromesodermal progenitor maintenance and axial elongation

**DOI:** 10.64898/2026.12.14.773908

**Authors:** Gökçe G. Agsu, Alex J. Kingston, Annabelle A.M. Wurmser, Chengyue Clara Zhang, Shabana Raji, Alice C. Yuen, Mantas Jonaitis, András Lakatos, Kevin J. Chalut, Ben J. Steventon, Srinjan Basu

## Abstract

A fundamental question in developmental biology is how chromatin remodelling and cell fate are coupled to tissue morphogenesis, specifically how cells respond to morphogenesis-generated mechanical forces, and how this response in turn shapes morphogenesis. Mechanosensitive nuclear envelope proteins transduce external forces through the cytoskeleton to the nucleus, yet their role during morphogenesis remains unclear. Here, we establish a 3D gastruloid model where we inducibly disrupt this nuclear mechanotransduction to uncover its role during axial elongation. During this morphogenetic process, naïve pluripotent cells differentiate via bipotent neuromesodermal progenitors (NMPs) into spinal cord progenitors or paraxial mesoderm. Using single-cell transcriptomics, confocal 3D image analysis and light-sheet microscopy, we show that nucleo-cytoskeletal decoupling impairs gastruloid elongation, disrupting both NMP maintenance and differentiation. Transcriptomic dysregulation is restricted to the posterior pole of the gastruloid, where mesoderm specification is most severely affected. Cell fate changes are consistent with reduced WNT, Notch and FGF/ERK signalling in the NMP population. Perturbed nuclear mechanotransduction also disrupts repressive histone mark deposition and preferentially impacts bivalent genes expressed at the posterior pole. Together, our findings establish nuclear mechanotransduction as a major regulator of cell signalling, chromatin state and fate decisions during axial elongation.

## Introduction

During embryo development, tissue maintenance and regeneration, cell fate transitions must be coupled to morphogenesis of the tissue but how this coupling is coordinated remains unclear. Because cells can both generate and sense mechanical forces (Hannezo and Heisenberg 2019), mechanical cues provide a natural link between cell fate transitions and morphogenesis. These include extracellular cues, such as extracellular matrix (ECM) remodelling (Engler et al. 2006; Mui et al. 2026), niche stiffness (Segel et al. 2019; Barriga et al. 2018; Baghdadi et al. 2024), cell-cell adhesion (Punovuori et al. 2019), mechanical stretch and tissue crowding (Gudipaty et al. 2017). How a cell senses and responds to these cues depends on its own mechanical state, which is determined by cell-intrinsic factors, including cytoskeletal forces (Biedzinski et al. 2020; Al Jord et al. 2022), cell cortex / surface remodelling (De Belly et al. 2021; Bergert et al. 2021; Naganathan, Popovic, and Oates 2022; Merle et al. 2025) and nuclear shape (McCreery et al. 2025). Regardless of their origin, these forces are propagated to the nucleus through a process called nuclear mechanotransduction (Maniotis et al. 1997; Chen 2008; Hamouda, Labouesse, and Chalut 2020; Niethammer 2021). Nuclear mechanotransduction affects the molecular composition and structural organisation of the nucleus (Talwar et al. 2013; Biedzinski et al. 2019; Al Jord et al. 2022), lamina structure and apico-basal polarity (Ihalainen et al. 2015), intracellular signalling (Uzer et al. 2018; Zhang et al. 2016) and molecular traffic across the nuclear envelope (Kassianidou, Kalita, and Lim 2019; Andreu et al. 2022). Through these routes, mechanical input reshapes chromatin states and transcription within the nucleus (Tajik et al. 2016; Le et al. 2016; Stephens et al. 2017; Almonacid et al. 2019; Nava et al. 2020; Goelzer et al. 2021; McCreery et al. 2025; Hamouda et al. 2025), linking the physical cellular environment to gene regulation and cell state (Le et al. 2016; Nava et al. 2020; Venturini et al. 2020; Lomakin et al. 2020). While we increasingly understand the molecular machinery underlying nuclear mechanotransduction, how these mechanisms operate within the heterogeneous mechanical landscape of a developing tissue remains an open question.

In complex tissues, variable cytoarchitecture between sub-compartments leads to the formation of mechanically distinct tissue regions (Iwashita et al. 2014; Thompson et al. 2019; Baghdadi et al. 2024), while morphogenetic processes such as apical constriction, symmetry breaking, axial elongation and tissue-folding exert dynamic forces on the tissue as a whole (Rauzi et al. 2015; Banavar et al. 2021; Merle et al. 2025). As such, mechanical heterogeneity can encode essential information about the appropriate spatiotemporal context of development (Shellard and Mayor 2021; Bubna-Litic, Charras, and Mayor 2025). Disrupting nuclear mechanotransduction during morphogenesis may therefore impair the ability of cells to respond appropriately to their local mechanical environment (Kingston et al. 2026), with consequences for cell fate specification and tissue development.

3D gastruloids provide a great minimal model system in which to interrogate the interplay between nuclear mechanotransduction and developmental cell fate specification in the context of morphogenesis. Gastruloids undergo rudimentary morphogenesis in the form of symmetry breaking and axial elongation (van den Brink et al. 2014; Beccari et al. 2018; Veenvliet et al. 2020; van den Brink et al. 2020; Moris et al. 2020), with bipotent neuromesodermal progenitors (NMPs) emerging during symmetry breaking and, subsequently, coupling sustained axial elongation with fate specification into progenitors committed to either neural or mesodermal lineages (Brown and Storey 2000; Tzouanacou et al. 2009; Henrique et al. 2015; Attardi et al. 2018). There is growing evidence that mechanotransduction plays an important role in this process with studies from avian and zebrafish embryos showing a fluid-to-solid tissue transition along the anteroposterior axis and tight coupling of cell fate specification to tissue deformation forces (Xiong et al. 2020; Banavar et al. 2021; Thomson, Muresan, and Steventon 2021; Bubna-Litic, Charras, and Mayor 2025). Recent studies using gastruloids further show that ECM components can influence axial elongation (Serrano Nájera, Delahaye, and Steventon 2026), pointing to cell proliferation and local actin-based compression contributing to a heterogeneous mechanical landscape along the anteroposterior axis of the tissue (Trani-Bustos et al. 2025). However, how the nucleus senses these mechanical changes and how nuclear mechanotransduction modulates cell fate specification during this morphogenetic process remains unknown.

To address this, we established a gastruloid model in which we can selectively disrupt nuclear mechanotransduction to uncover its role in the specification and differentiation of the NMP niche. Specifically, we abrogate the linker of nucleoskeleton and cytoskeleton (LINC) complex, a major protein complex through which mechanical cues are transduced to the nucleus (Padmakumar et al. 2005; Crisp et al. 2006; Haque et al. 2006; Lombardi et al. 2011; Uzer, Rubin, and Rubin 2016; Arsenovic et al. 2016). The LINC complex spans the perinuclear space and mediates physical continuity between the ECM, cytoskeleton and chromatin within the nucleus, providing the means for mechanical forces to directly alter genomic topology and transcription (Isermann and Lammerding 2013; Alam et al. 2016). We find that decoupling the LINC complex disrupts fate choice and axial elongation in gastruloids, with transcriptional signatures indicating impaired NMP maintenance/specification, differentiation and anteroposterior patterning. We determine that affected gene regulatory networks are associated with cell signalling pathways and deposition of repressive histone marks. In summary, our findings identify nuclear mechanotransduction as a key regulator linking tissue mechanics to signalling and chromatin state during posterior embryonic cell fate specification and axial elongation.

## Results

### Impaired nuclear mechanotransduction limits axial elongation

To establish the role of nuclear mechanotransduction during axial elongation in gastruloids, we leveraged mouse embryonic stem cells (mESCs) harbouring a doxycycline-inducible, mRFP-tagged, dominant-negative truncated form of the outer nuclear membrane LINC complex component Nesprin-2G (DN-SR-KASH, hereafter SRK), which lacks the N-terminal calponin homology (CH) actin-binding domains but retains the C-terminal KASH domain that interacts with SUN proteins, the inner nuclear membrane component of the LINC complex (**Figure 1A**) (Hamouda et al. 2025; Kingston et al. 2026). Upon doxycycline addition (+DOX), overexpressed SRK outcompetes the endogenous Nesprin-2G for binding to SUN proteins while being unable to bind F-actin due to the absence of its CH domains. This effectively uncouples the nucleus from the actin cytoskeleton, disrupting force transmission across the LINC complex without affecting chromatin recruitment at the nuclear periphery (Luxton et al. 2010; Lombardi et al. 2011). We grew gastruloids from mESCs harbouring this construct with and without doxycycline for 120 hours, the time point at which axial elongation and presomitic mesoderm (PSM) / spinal cord progenitor (SCP) specification are typically observed (**Figure 1B**) (Beccari et al. 2018). To quantify axial morphogenesis, we conducted wide-field and confocal microscopy of gastruloids and then measured complementary morphometric descriptors of gastruloid shape: major axis length and Feret’s diameter, which capture tissue extension along the anteroposterior body axis, as well as aspect ratio, which reflects the degree of tissue anisotropy. While uninduced or doxycycline-treated wildtype gastruloids underwent axial elongation robustly, SRK gastruloids exhibited impaired elongation, with reduced major axis length, Feret’s diameter and aspect ratio (**Figure 1C-F, Figure S1, Figure S2**). Notably, this phenotype was associated with a loss of actin enrichment at the posterior pole (**Figure S3**), previously linked to a loss of elongation (Trani-Bustos et al. 2025), but not with impaired proliferation: immunofluorescence analysis revealed no change in the proportion of cells immunoreactive for the proliferative markers Ki67 and phospho-histone H3 in SRK-induced gastruloids **(Figure S4**). These data show that LINC-decoupling impairs actin organisation and axial elongation in 3D gastruloids without having an impact on cell proliferation.

**Figure 1.**
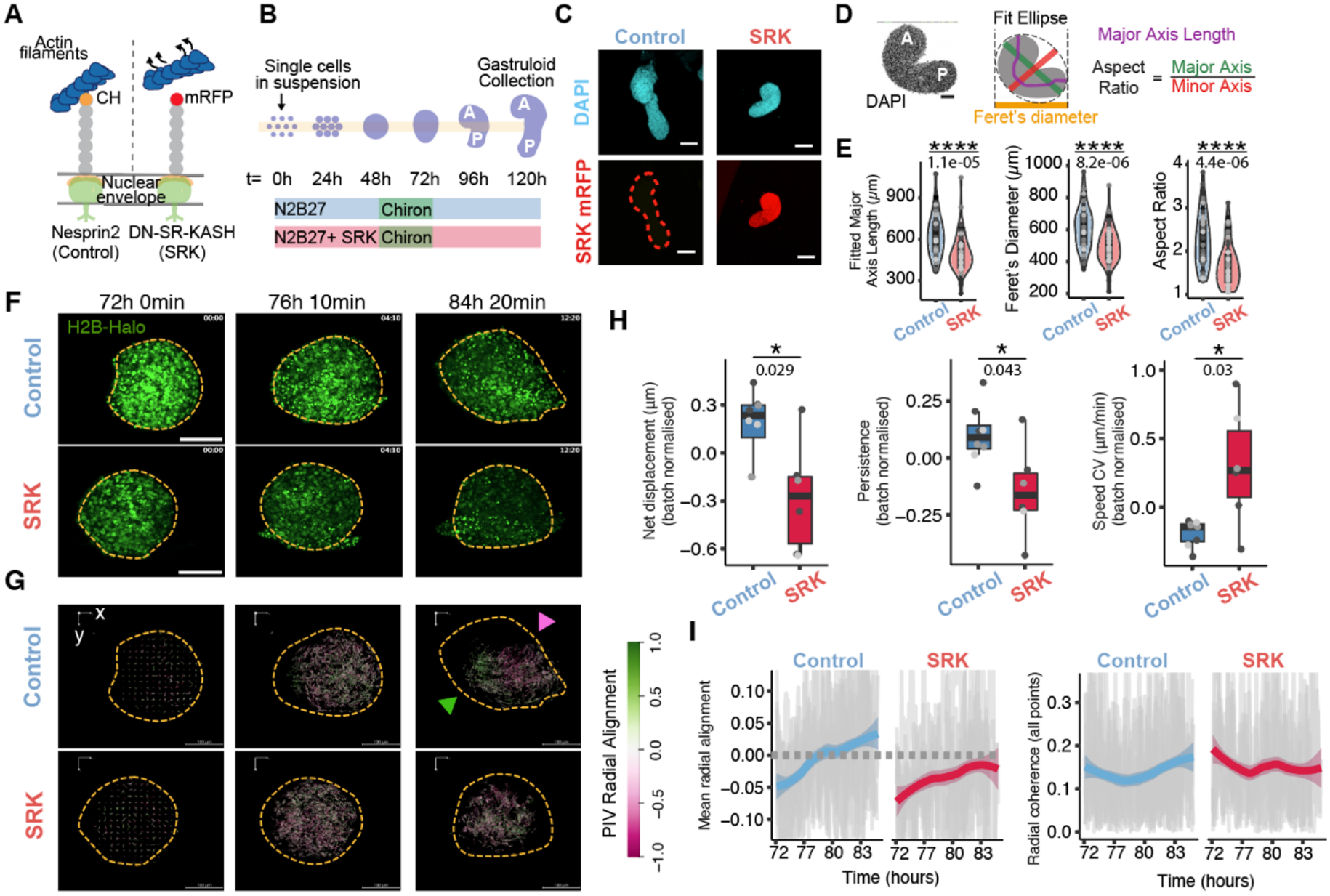
Nucleo-cytoskeletal decoupling impairs gastruloid elongation and tissue flow. **(A)** Schematic of the SRK construct. In control cells, Nesprin2 links actin filaments to the nuclear envelope. Expression of a dominant-negative SRK (DN-SR-KASH) fused to mRFP disrupts LINC complex-mediated nucleus-cytoskeletal coupling. **(B)** Experimental workflow. N2B27 ± SRK cells were aggregated to form gastruloids and differentiated with a CHIRON pulse at 48h. Samples were collected and analysed at 120h, having been through symmetry breaking and establishment of anterior (A) and posterior (P) domains. **(C)** Representative confocal Z-projections of control and SRK gastruloids stained for DAPI (cyan). Scale bar, 200μm. **(D)** Quantification strategy: Gastruloids were segmented using DAPI signal and fitted with an ellipse to extract major and minor axes, aspect ratio, and Feret’s diameter. Marker intensities were projected onto the major axis, oriented A-to-P, and binned for spatial analysis. Scale bar, 200μm. **(E)** Morphometric analysis: Gastruloid area was unchanged between conditions (ns), whereas SRK expression reduced major axis length (**), aspect ratio (*) and Feret’s diameter (**), indicating impaired axial elongation. Each dot represents one gastruloid. Violin plots show median and interquartile range. Two-tailed Wilcoxon rank-sum; n = 46 (control), 57 (+DOX) per condition, across 9 biological replicates. **(F)** Representative time-lapse Z-projections of gastruloid development in control and induced tissues spanning 72h – 84h 20min. Scale bars 100µm. **(G)** Representative pseudotrack images depicting processed 3D particle image velocimetry (PIV) data from panel (F), coloured by radial alignment. **(H)** Boxplots depicting pseudotrack displacement, persistence and velocity between control and induced gastruloids. 17000 pseudotracks from *n* = 8 (control), 6 (SRK) gastruloids spanning 3 independent differentiations. Wilcoxon rank-sum. Each dot represents one gastruloid. **(I)** Line plots showing change in radial alignment (left) and coherence (right) over time. 17000 pseudotracks from *n* = 8 (control), 6 (SRK) gastruloids spanning 3 independent differentiations. Grey lines show individual tracks and ribbon is standard error of the mean (SEM). Box plots show median values (line), interquartile range (box) and data range excluding outliers (whiskers).

**Figure S1.**
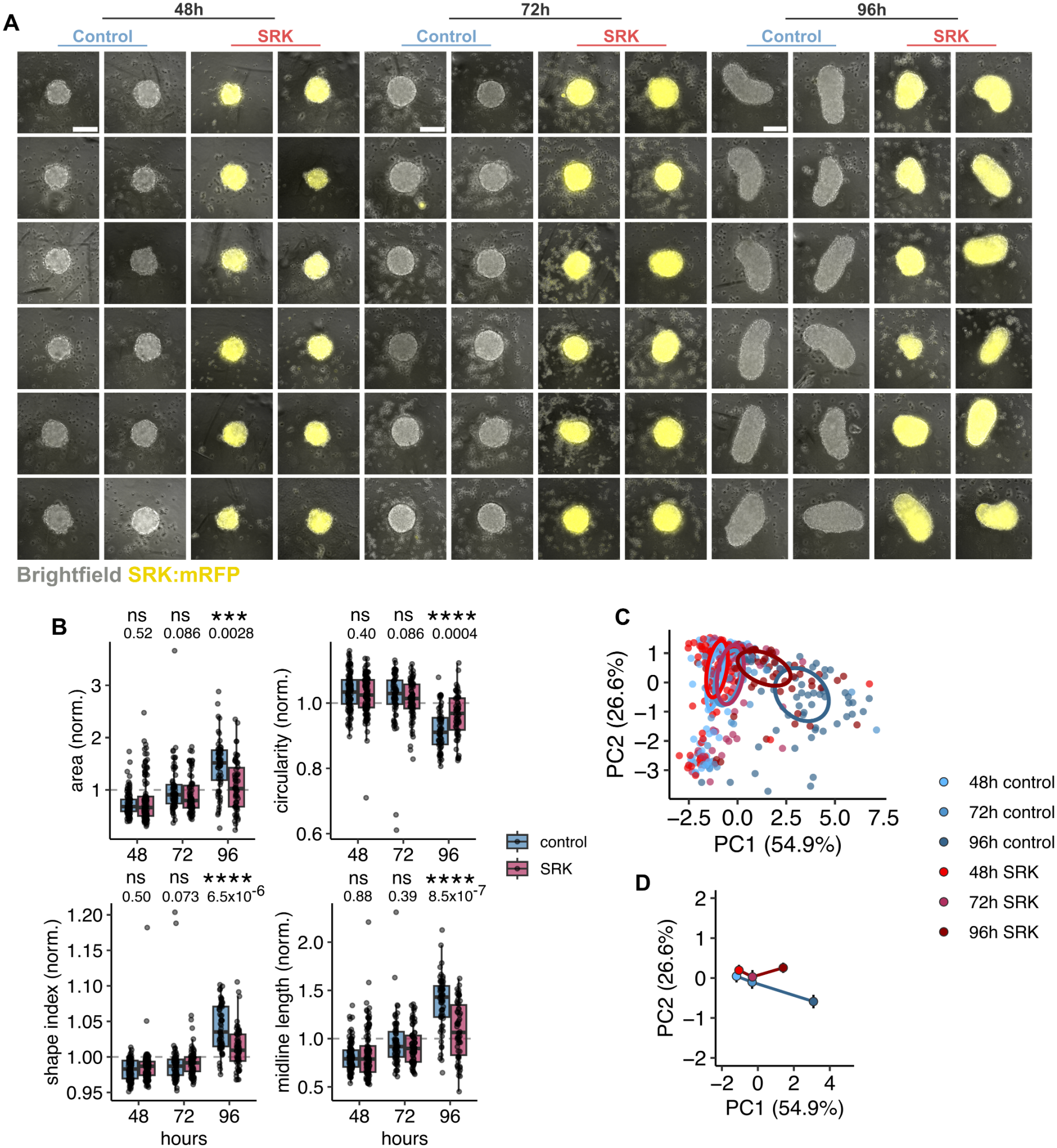
Doxycycline-induced nucleo-cytoskeletal decoupling alters gastruloid morphology at the onset of elongation. **(A)** Representative live widefield images of control and DN-SRK-KASH (SRK) gastruloid development spanning 48h-96h. Scale bars 200µm. **(B)** Boxplots comparing 2D morphometric descriptors of control and SRK gastruloids over time. N = 107 control, 113 SRK (48h); 66 control, 71 SRK (72h); 60 control, 58 SRK (96h) from 4 independent differentiations. Points are individual gastruloids. Two-tailed Wilcoxon rank-sum test. **(C)** Principal component analysis (PCA) plot of all non-autocorrelated morphometric descriptors. Points are individual gastruloids coloured by timepoint and condition. **(D)** PCA plot depicting the geometric centroid of each cluster in (C). Error bars are SEM in both dimensions. Boxplots depict the median values (line), interquartile range (box) and data range excluding outliers (whiskers).

**Figure S2.**
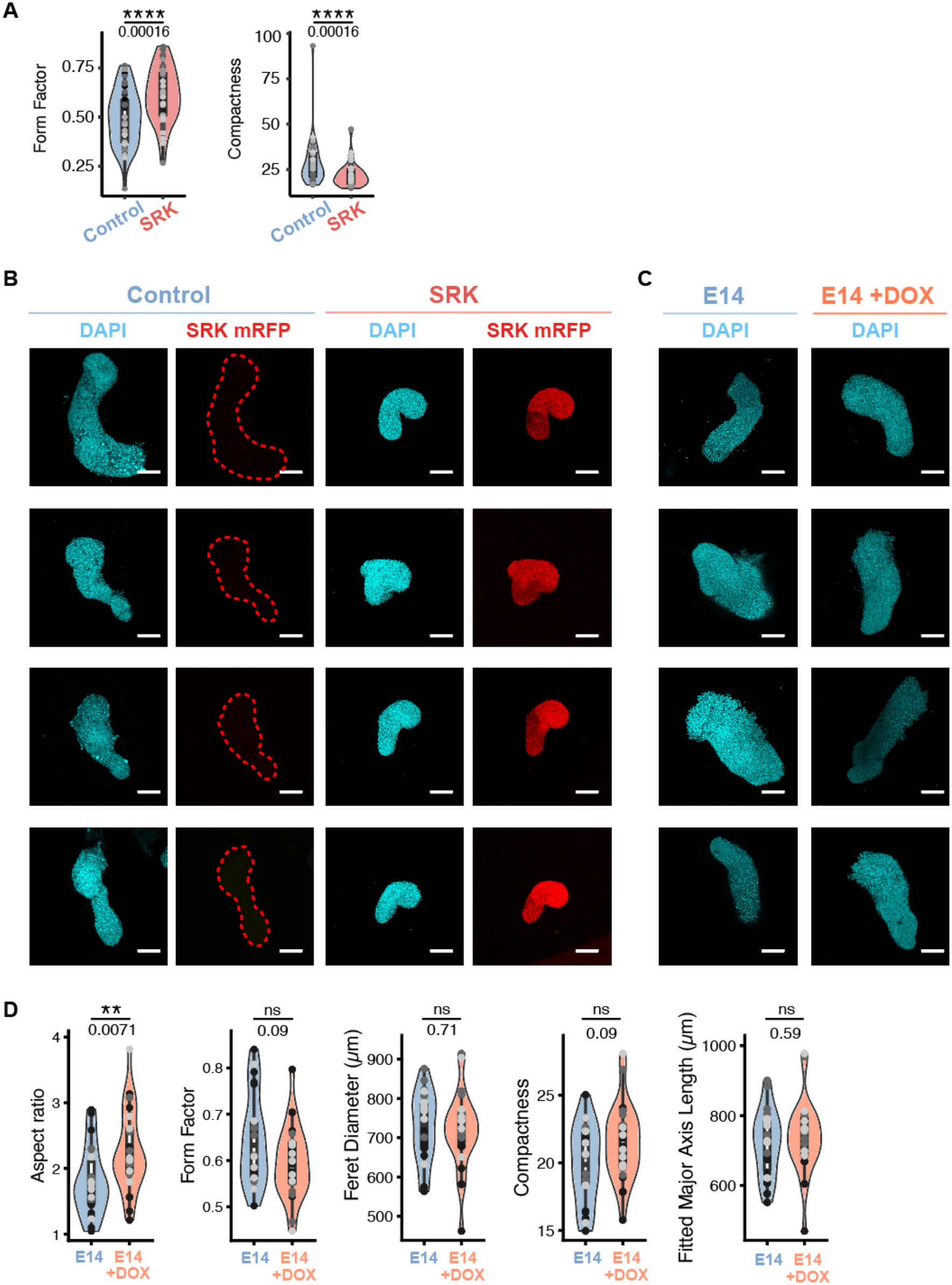
Doxycycline-induced nucleo-cytoskeletal decoupling alters gastruloid morphology, whereas doxycycline alone does not. **(A)** Morphometric analysis: Gastruloid form factor and compactness. Each dot represents one gastruloid. Violin plots show median and interquartile range. Two-tailed Wilcoxon rank-sum; n = 46 (Control), 57 (+DOX) per condition, across 9 biological replicates. **(B)** Representative confocal Z-projections of gastruloids generated from the SRK cell line, comparing Control (left) and SRK (+DOX, right) conditions. DAPI (cyan) marks nuclei, SRK mRFP (red) reports induction of the dominant-negative KASH construct. mRFP signal is absent in Control gastruloids and robustly induced across independent SRK examples, confirming construct expression. Scale bars, 200 μm. **(C)** Representative DAPI-stained images of gastruloids derived from parental E14 WT cells in the absence of the SRK construct, cultured without (Control) or with (+DOX) doxycycline, in the absence of the SRK construct. Gross morphology is comparable between conditions, indicating that doxycycline treatment alone does not account for the morphological changes observed in panel A. Scale bars, 200μm. **(D)** Quantification of gastruloid size and shape in E14 Control versus E14 +DOX gastruloids derived from parental E14 WT cells: gastruloid aspect ratio, form factor, Feret diameter, compactness and fitted major axis length. Violin plots show the distribution of individual gastruloids with median and interquartile range. (Wilcoxon rank-sum test).

**Figure S3.**
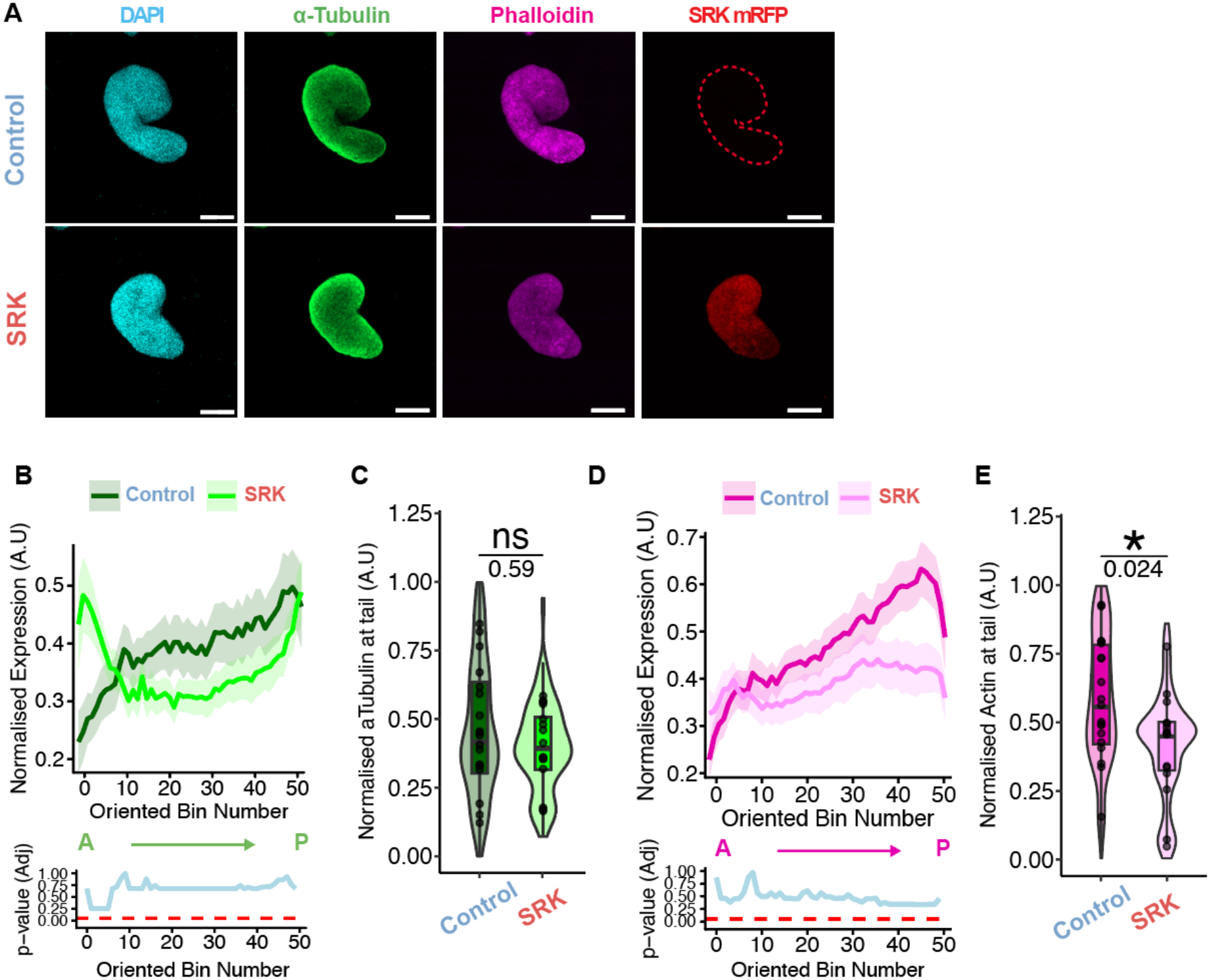
Nucleo-cytoskeletal decoupling disrupts actin enrichment at the posterior pole. **(A)** Representative confocal Z-projections of control and SRK gastruloids stained for DAPI (cyan), a-tubulin (green), actin (magenta), and SRK-mRFP (red). Scale bar, 100μm. **(B)** Spatial distribution of a-tubulin expression along the anterior-posterior axis. Lower panel shows adjusted *p* values for bin-wise comparisons (red dashed line, significance threshold). *n* = 19 (control), 16 (SRK) gastruloids from 3 independent differentiations. Two-tailed Wilcoxon rank-sum test with Benjamini-Hochberg adjustment. Ribbon is SEM. **(C)** Violin plot depicting posterior a-tubulin signal in each condition. *n* = 19 (control), 16 (SRK) gastruloids from 3 independent differentiations. Two-tailed Wilcoxon rank-sum test. **(D)** Spatial distribution of actin expression along the anterior-posterior axis. Lower panel shows adjusted *p* values for bin-wise comparisons (red dashed line, significance threshold). *n* = 19 (control), 16 (SRK) gastruloids from 3 independent differentiations. Two-tailed Wilcoxon rank-sum test with Benjamini-Hochberg adjustment. Ribbon is SEM. **(E)** Violin plot depicting posterior actin signal in each condition. *n* = 19 (control), 16 (SRK) gastruloids from 3 independent differentiations. Two-tailed Wilcoxon rank-sum test. Box plots show median values (line), interquartile range (box) and data range excluding outliers (whiskers).

**Figure S4.**
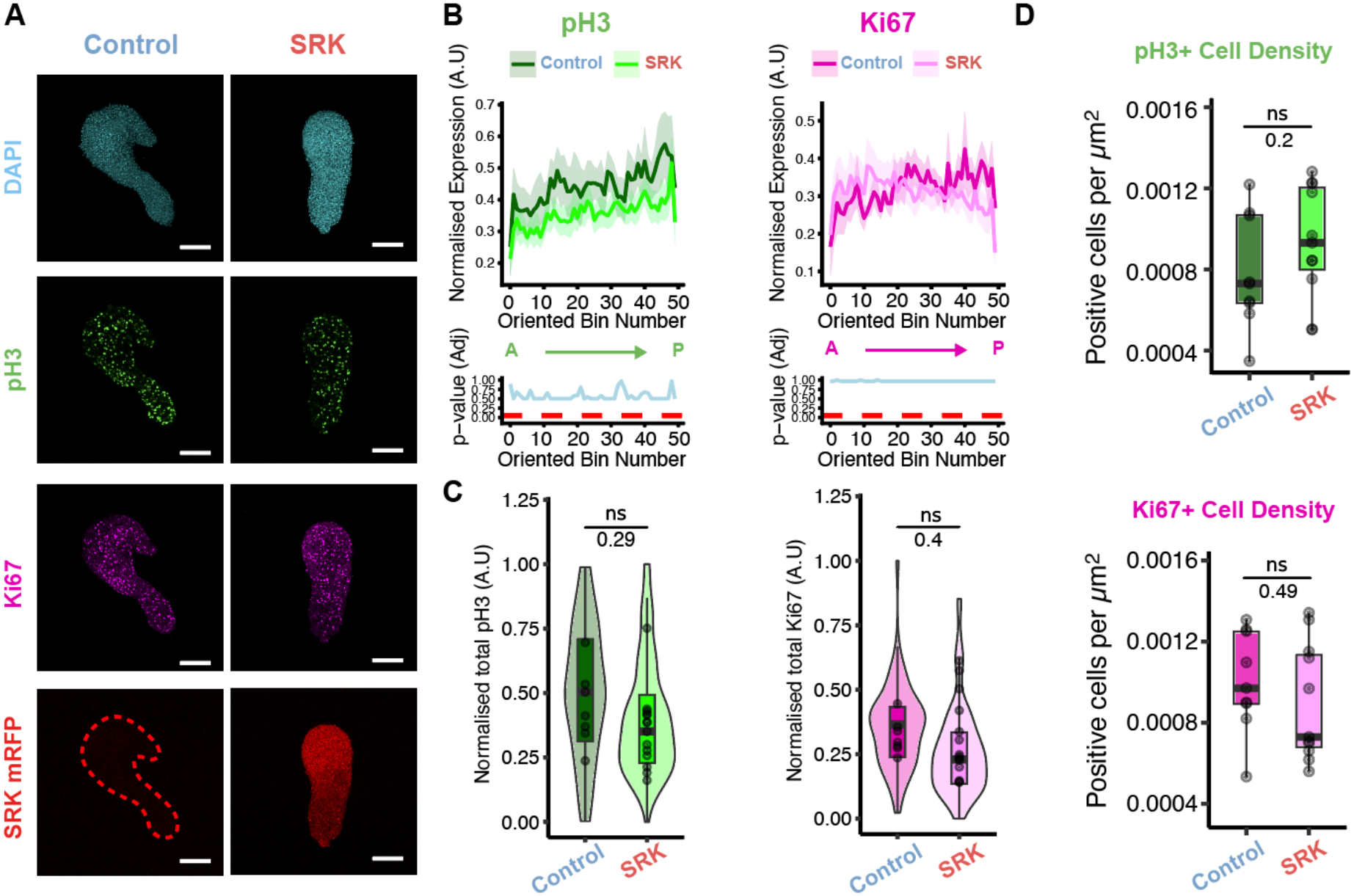
Nucleo-cytoskeletal decoupling does not alter proliferation or cell cycle activity in gastruloids. **(A)** Representative confocal Z-projections of Control and SRK gastruloids stained for DAPI (nuclei, cyan), pH3 (mitotic marker, green), Ki67 (proliferation marker, magenta), and SRK mRFP (construct reporter, red). SRK mRFP signal confirms induction in the SRK condition and is absent in Control. Scale bars, 200μm. **(B)** Spatial profiles of normalised pH3 (left) and Ki67 (right) expression across gastruloids, plotted along oriented bin number (spanning the anteroposterior axis) for Control and SRK conditions. Lines and shading represent mean ± SEM across gastruloids. Lower panels show adjusted *p*-values per bin (blue line), with the red dashed line indicating the significance threshold (*p* = 0.05). Values remaining above the threshold across all bins indicate no significant positional difference between conditions. **(C)** Quantification of total normalised pH3 (left) and Ki67 (right) signal per gastruloid in Control versus SRK conditions. Violin plots show the distribution of individual gastruloids with median and interquartile range overlaid; ns, not significant (Wilcoxon rank-sum) **(D)** Box and whisker plots of pH3+ (left) and Ki67+ (right) cell density, normalised to gastruloid area, in Control versus SRK conditions.

**Figure S5.**
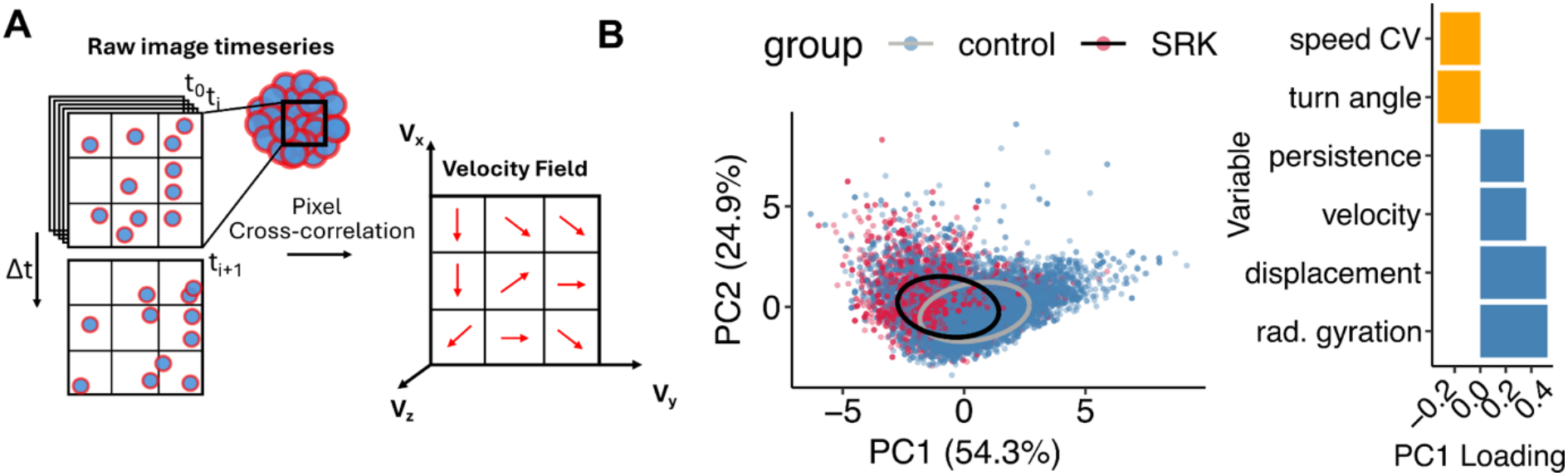
Nucleo-cytoskeletal decoupling disrupts gastruloid cell flows. **(A)** Schematic of 3D PIV analysis workflow. **(B)** PCA plot depicting SRK and control pseudotracks in principal component (PC) space and PC loadings contributing to PC1, ellipses on PCA plot represent standard deviation (SD) in two dimensions. Rad. gyration, radial gyration; speed CV, speed coefficient of variation.

### Impaired nuclear mechanotransduction decreases tissue flow velocity and order

To establish if the loss of axial elongation in SRK gastruloids was reflected in collective cell flows during axis establishment, we leveraged live dual-view dual-illumination light-sheet imaging (LSM) of whole gastruloids from 72-96 hours in culture to capture early elongation in the tissues (**Figure 1F**) (van den Brink et al. 2014). Using particle image velocimetry (PIV) analysis, we extracted bulk cell flows in 3D and compared cell movement across induced and uninduced gastruloids (**Figure S5A**) (Pereyra et al. 2021; Thielicke and Sonntag 2021; Serrano Nájera, Delahaye, and Steventon 2026; Daga et al. 2026). Assessment of pseudotrack similarity by principal component analysis (PCA) revealed separation of tracks by condition along PC1, pointing to overall disruption of cell flows in induced tissues (**Figure S5B**). Specifically, PIV analysis revealed a net decrease in flow velocity, overall displacement and flow persistence in SRK-induced tissues (**Figure 1G-H**). We next captured the dynamics of elongation in our data by quantifying the radial alignment and radial coherence of pseudotracks over time. The observed increases in both metrics suggest that there were coordinated radial flows in control tissues during elongation, which were reduced in SRK gastruloids (**Figure 1I**). Taken together, these data are consistent with a role of LINC complex-decoupling in driving a loss of tissue scale organisation of cell flows during axis establishment, which may in turn be driving the impaired axial elongation in SRK gastruloids.

### Impaired nuclear mechanotransduction leads to dysregulation of the NMP cell state

Given the crucial role of NMP progeny in driving axial elongation of the tailbud (Sambasivan and Steventon 2020), we hypothesised that altered differentiation dynamics of the NMP population may be responsible for the disrupted morphology and tissue flows upon nucleo-skeletal decoupling (**Figure 1**). We therefore used quantitative immunofluorescence to profile the expression of T/BRA and SOX2, marker genes known to be co-expressed in NMPs **(Figure 2A-B)**. By quantifying normalised marker expression along the major axis, we observed that SRK gastruloids exhibited a reduction in T/BRA and SOX2 expression at the posterior pole **(Figure 2C-D)**. Finally, we also validated the expression of the SRK construct itself. SRK mRFP signal was detected along the full anteroposterior axis in DOX-induced conditions, though with a reduction in intensity toward the posterior end (**Figure 2A-D**). Taken together, these data suggest that LINC complex-based nuclear mechanotransduction instructs fate allocation during gastruloid morphogenesis.

**Figure 2.**
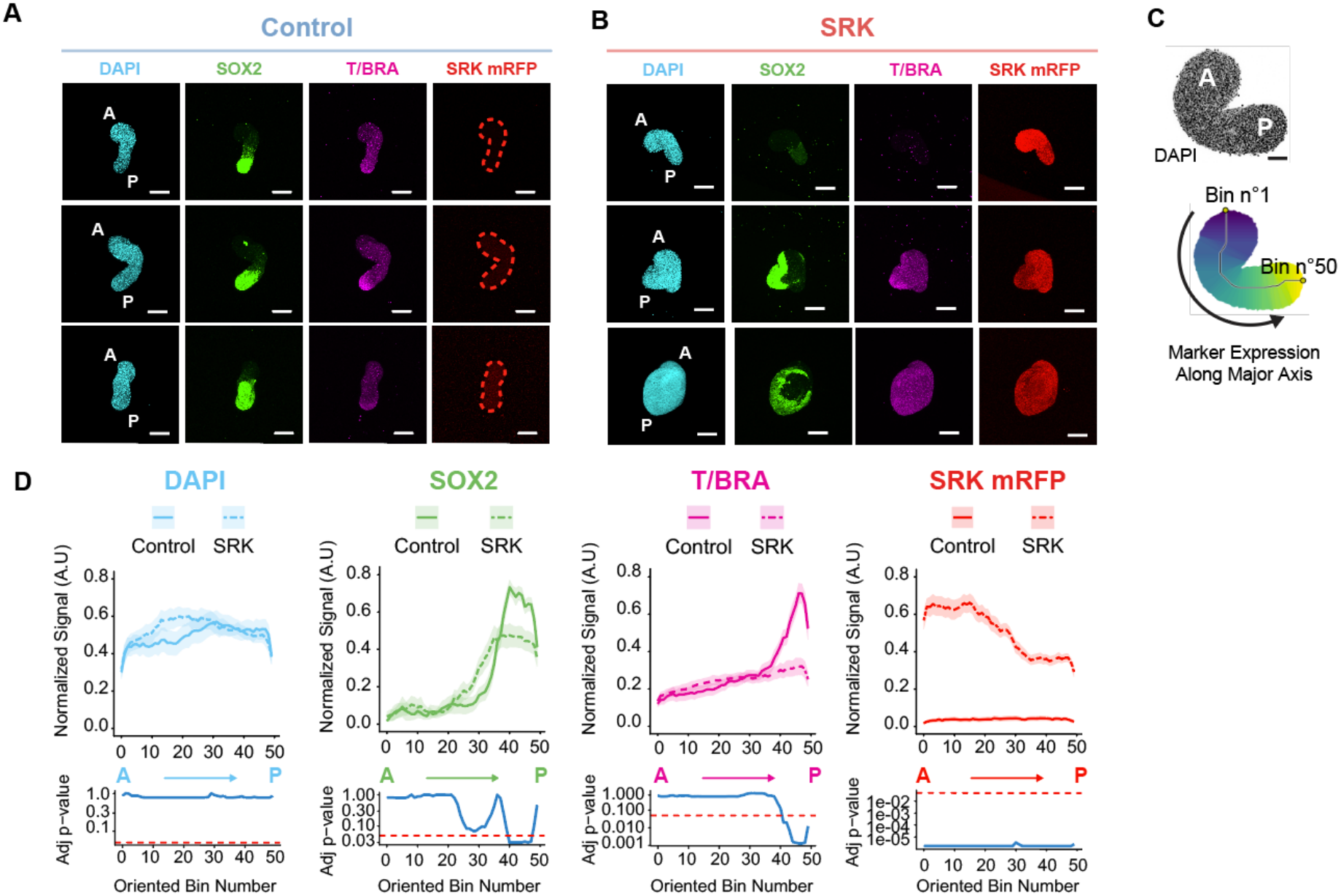
Nucleo-cytoskeletal decoupling leads to reduced posterior expression of NMP markers SOX2 and T/BRA. **(A)** Representative confocal Z-projections of control gastruloids stained for DAPI (cyan), SOX2 (green), T/BRA (magenta), and SRK-mRFP (red). Scale bar, 200μm. **(B)** Representative confocal Z-projections of SRK gastruloids. Scale bar, 200μm. **(C)** Quantification strategy: Gastruloids were segmented using DAPI signal and marker intensities were projected onto the major axis, oriented A-to-P, and binned for spatial analysis. **(D)** Spatial patterning along the anterior-posterior axis. Normalized signal intensity profiles (mean ± SEM) for DAPI, SOX2, T/BRA, and SRK-mRFP across oriented bins from A to P. Adjusted p values for bin-wise comparisons are shown below (red dashed line, significance threshold). SRK expression alters SOX2 and T/BRA distribution along the axis while overall nuclear distribution (DAPI) remains comparable. n = 15 (control), 17 (SRK) per condition. Lines and shading represent mean ± SEM across gastruloids.

### Impaired nuclear mechanotransduction depletes NMP pool and disrupts mesodermal specification

To further characterise transcriptomic differences in LINC complex-decoupled NMP specification and differentiation, we performed SPLiT-seq transcriptomic profiling on 120-hour gastruloid samples with and without DOX induction **(Figure 3A, Figure S6)** (Rosenberg et al. 2018). In total, we obtained 14357 high-quality single-cell profiles across two biological replicates per condition (**Figure S6A-B**). Leiden clustering of these data revealed 13 distinct cell states, spanning progenitor, neural, and mesodermal lineages (**Figure 3A**). Cells were annotated using known marker genes (**Figure S6C**) and by projecting our gastruloid data onto an atlas of mouse gastrulation and early organogenesis (Pijuan-Sala et al. 2019). We confirmed expression of endogenous Nesprin isoforms did not differ between treatment conditions, confirming the observed effects were due to SRK-dependent decoupling of the complex (**Figure S6D**). Cell type label transfer showed broad agreement of our annotations to corresponding embryonic tissues and mid-gastrulation timepoints (**Figure S7A-D**). Differential abundance analysis showed a marked reduction in NMP and pre-somitic mesoderm (PSM) abundance in DOX-treated tissues, contrasting with an enrichment in primed and spinal cord progenitor (SCP) clusters (**Figure 3B**). Somitic clusters showed mixed response to SRK induction, with no net abundance change when subclusters were considered as a single unit.

**Figure 3.**
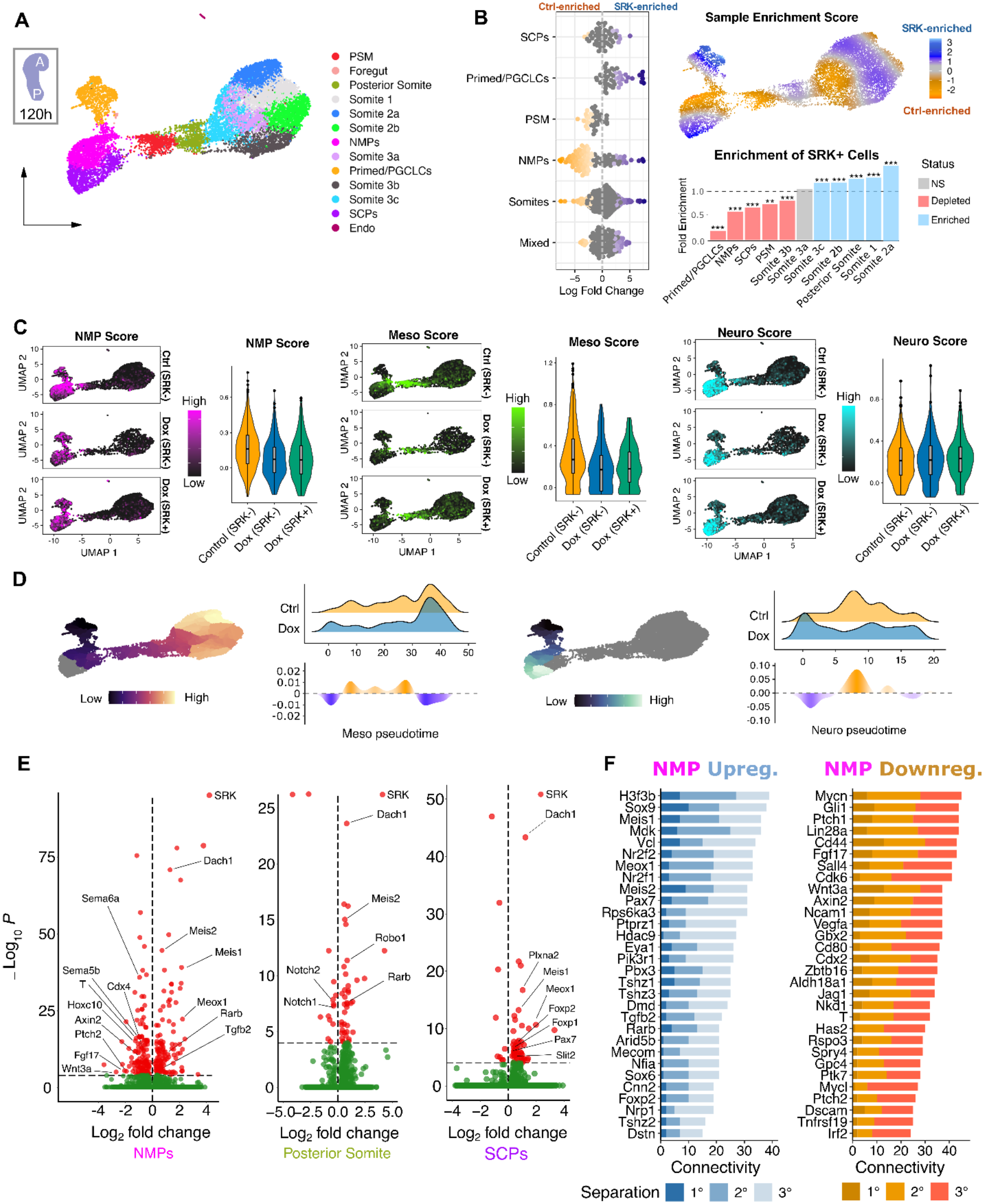
Nucleo-cytoskeletal decoupling disrupts posterior NMP maintenance and differentiation. **(A)** UMAP embedding of single-cell transcriptomic data from 120h gastruloids. Major populations include primed/PGCLCs, neuromesodermal progenitors (NMPs), presomitic mesoderm (PSM), somite subtypes (Somite 1-3c), spinal cord progenitors (SCPs), foregut, and endoderm (Endo). **(B)** Differential abundance analysis comparing control and SRK-expressing gastruloids. Left: log fold change per cell type, with Ctrl-enriched populations (orange) and SRK-enriched (blue). Top right: UMAP coloured by sample enrichment score, highlighting spatial distribution of condition-biased populations. Bottom right: fold enrichment of SRK-positive (SRK+) cells across annotated clusters. Bars are coloured by fold enrichment status (NS, grey; Depleted, red; Enriched, blue). Significance assessed by Fisher’s exact test with Benjamini-Hochberg correction for multiple testing; p adjusted = 4.3e-62 (Primed/PGCLC), 5.1e-14 (NMPs), 9.3e-10 (SCPs), 4.5e-3 (PSM), 7.6e-4 (Somite 3b), 7.1e-1 (Somite 3a), 8.6e-4 (Somite 3c), 6.7e-7 (Somite 2b), 4.3e-5 (Posterior Somite), 4.1e-13 (Somite 1), 1.7e-48 (Somite 2a). **(C)** Gene module scores for NMP, mesodermal (Meso), and neural (Neuro) identity programmes projected onto UMAPs (left) and compared across conditions (Control SRK-negative (SRK-), DOX SRK-negative (SRK-), DOX SRK-positive (SRK+)) by violin plot (right). **(D)** Pseudotime analysis along the mesodermal (left) and neural (right) lineage trajectories. UMAPs show pseudotime progression (low-high). Density plots above compare Ctrl and DOX distributions along pseudotime; difference curves below highlight shifts in cell density between conditions. **(E)** Volcano plots of differentially expressed genes in Posterior Somite, NMP, and SCP populations, comparing Control versus SRK (+DOX) conditions. Significantly up-/down-regulated genes are shown in red, non-significant genes in green. Dashed lines indicate fold-change and adjusted p-value thresholds. Select genes of interest are labelled. **(F)** STRING analysis of NMP cell state reveals loss of signalling pathways and chromatin regulators. Significance levels * p < 0.05, **<0.01, *** p < 0.001.

**Figure S6.**
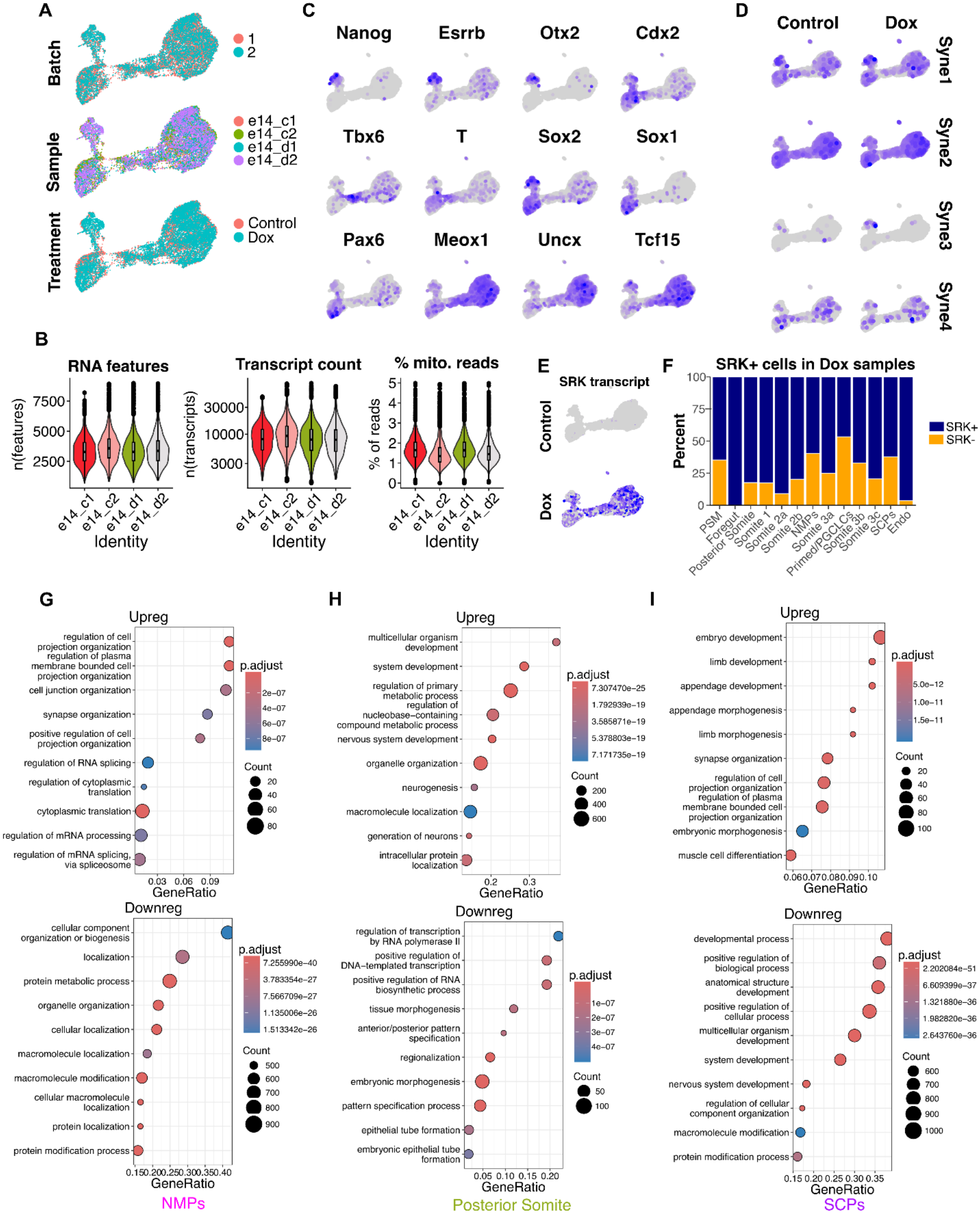
Quality control of single-cell data and gene ontology (GO) analysis. **(A)** UMAP plots depicting gastruloid cell transcriptomes coloured by batch (top), sample (middle) and treatment (bottom). **(B)** Violin plots showing feature count (left), transcript count (middle) and percentage of mitochondrial reads (right), split by gastruloid sample. **(C)** UMAP plots showing expression of key cell type marker genes, undifferentiated progenitors (*Nanog*, *Esrrb, Otx2*), NMPs (*Cdx2, T, Sox2*), mesodermal progenitors (*Tbx6, T*), neural progenitors (*Sox2, Sox1, Pax6*), early somites (*Meox1, Uncx, Tcf15*). **(D)** UMAP plots depicting expression of endogeneous Nesprin isoforms between conditions. **(E)** UMAP plots split by condition depicting SRK expression. **(F)** Barchart showing proportion of SRK-positive (SRK+) cells in each cell type in DOX-treated samples. Bottom panels: Dot plots comparing GO terms derived from DEGs in **(G)** NMPs **(H)** posterior somites and **(I)** SCPs, with specific terms for upregulated (upper) and downregulated genes (lower).

**Figure S7.**
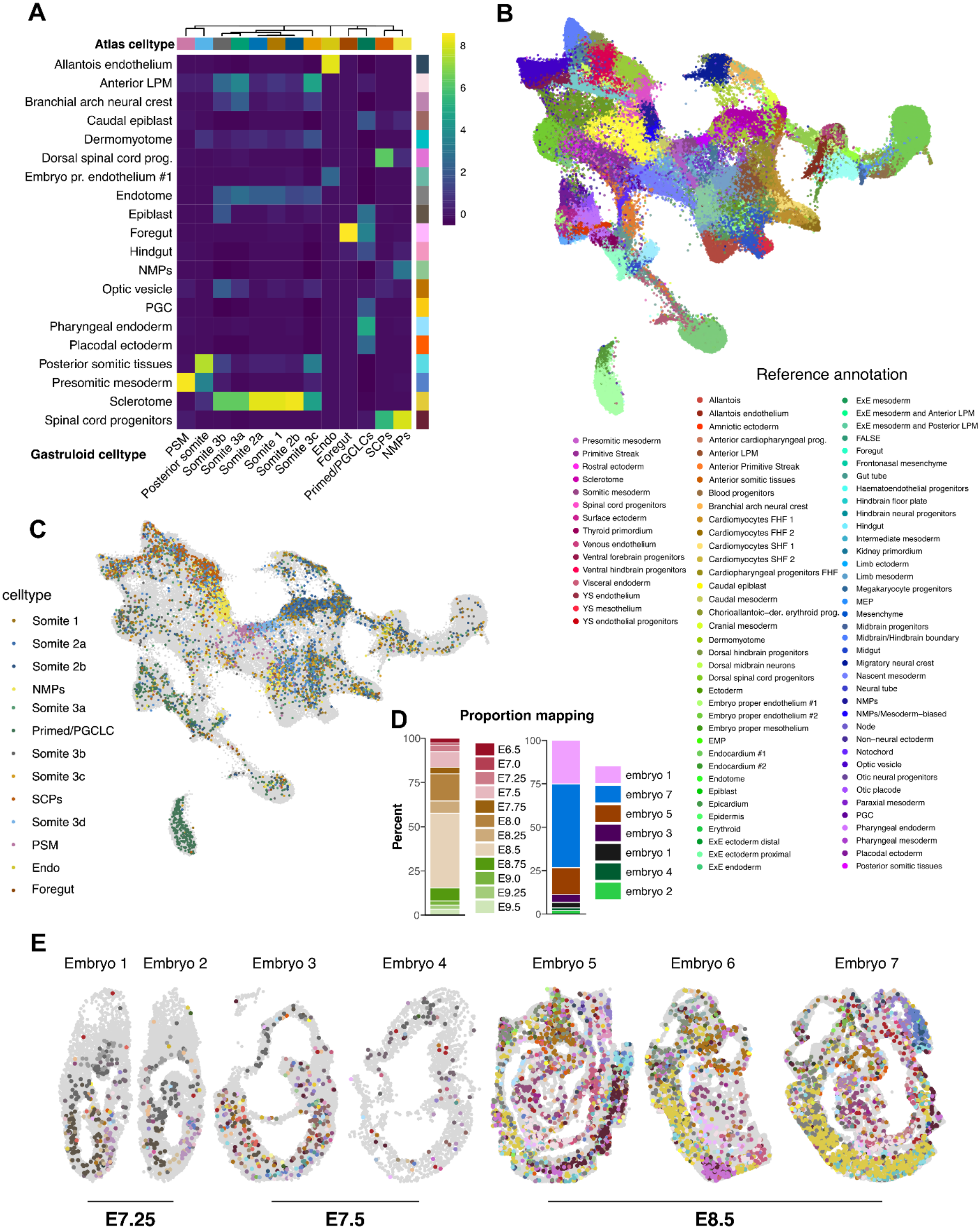
Mosaic integration with a spatiotemporal transcriptomic atlas of mouse gastrulation. **(A)** Heatmap of transcriptional similarity between gastruloid cell types (rows) and reference atlas cell types (columns). Colour scale indicates normalised mapping proportion. **(B)** Reference UMAP of all spatiotemporal atlas cells (Harland et al. 2024) coloured by atlas annotation. **(C)** UMAP depicting gastruloid cell types projected onto reference UMAP embeddings after mosaic integration, coloured by query cell type. **(D)** Barcharts depicting query cell type mapping proportions to reference stage (left) and seqFiSH embryo (right). **(E)** Gastruloid cells projected onto reference seqFiSH spatial embeddings by nearest-cell coordinate transfer, coloured by query cell type.

**Figure S8.**
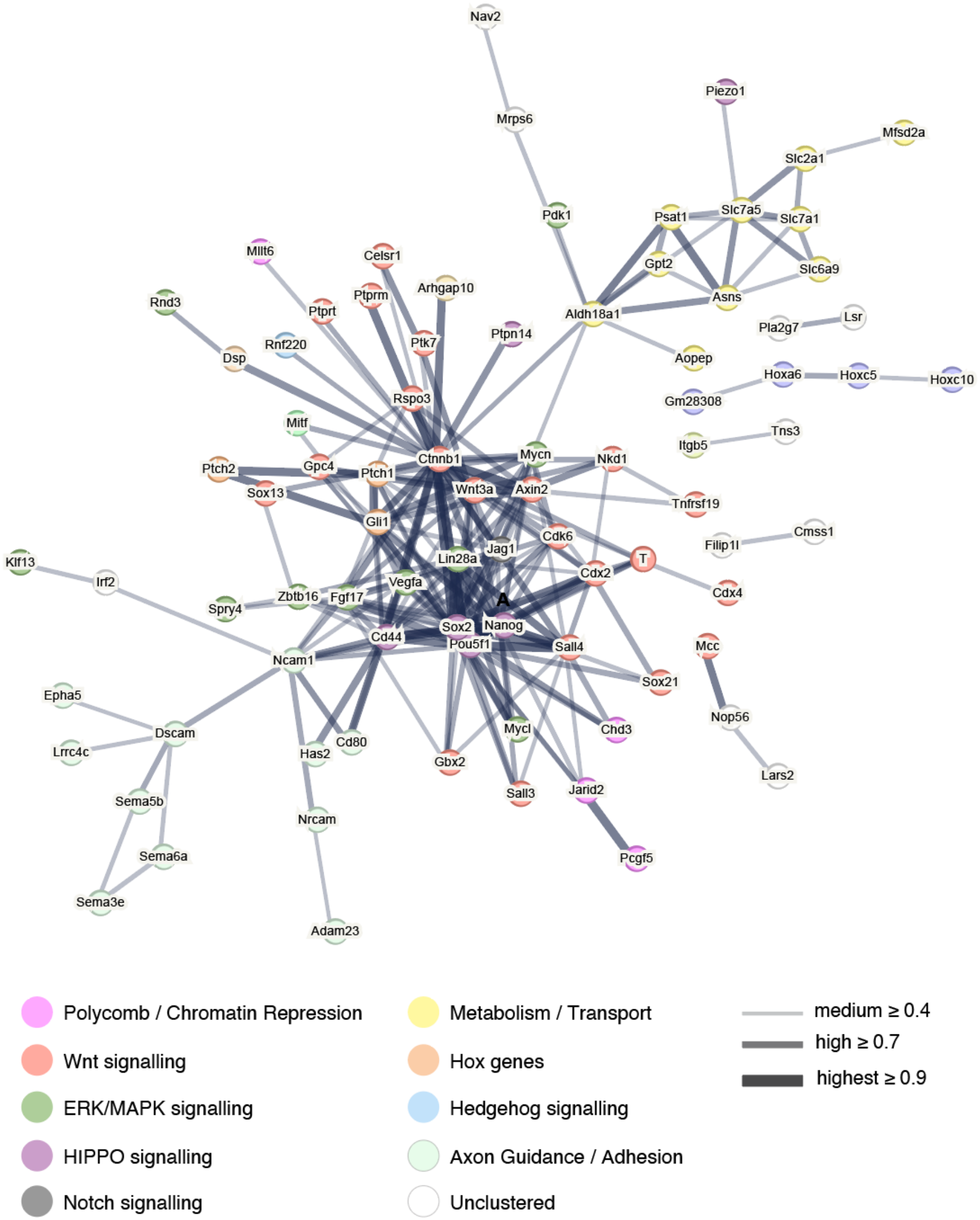
STRING network analysis of genes downregulated in NMPs following nuclear mechanics perturbation. Protein-protein interaction network of differentially expressed genes downregulated in NMPs after perturbation of nuclear mechanics (adjusted *p* < 0.01, log₂ fold change < −0.5). Edge thickness indicates interaction confidence score (medium, high and highest). Nodes are coloured by functional category: Polycomb/chromatin repression, WNT, ERK/MAPK, HIPPO, Notch and Hedgehog signalling, metabolism/transport, Hox genes, and axon guidance/adhesion. Genes not assigned to a category are shown in white.

**Figure S9.**
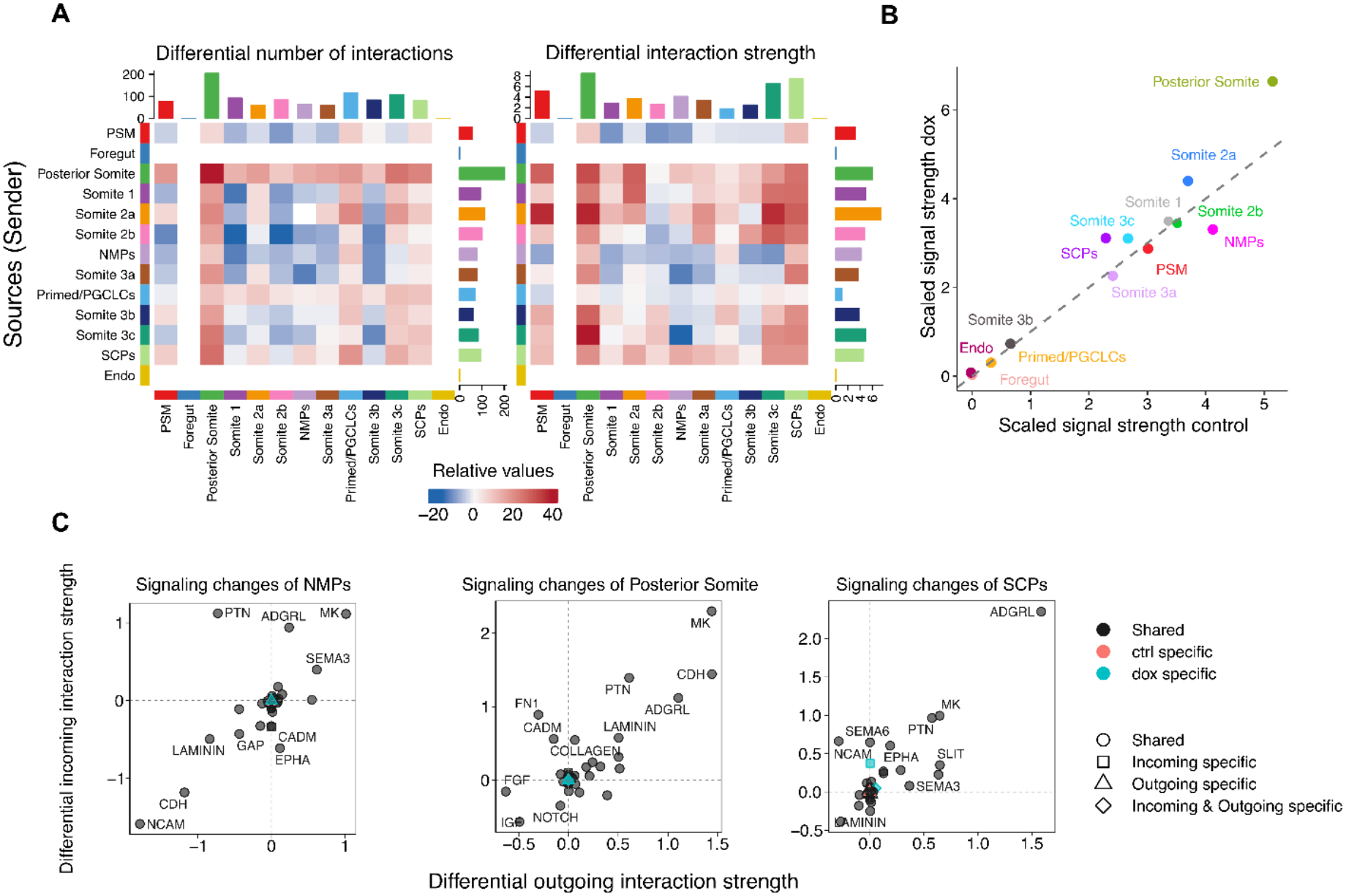
Nucleo-cytoskeletal decoupling alters signalling activity in SRK-induced gastruloids. **(A)** Heatmap depicting differential interaction number (left) and strength (right) between SRK-induced and control cells across conditions, inferred using CellChat v2. Red = enriched in SRK, blue = enriched in control. **(B)** Scatter plot depicting differential signalling strength between control and induced samples in each cell type. **(C)** Scatter plots showing pathway specific changes in incoming and outgoing interaction strength between induced and control samples in NMPs (left), posterior somite (centre) and SCPs (right).

**Figure S10.**
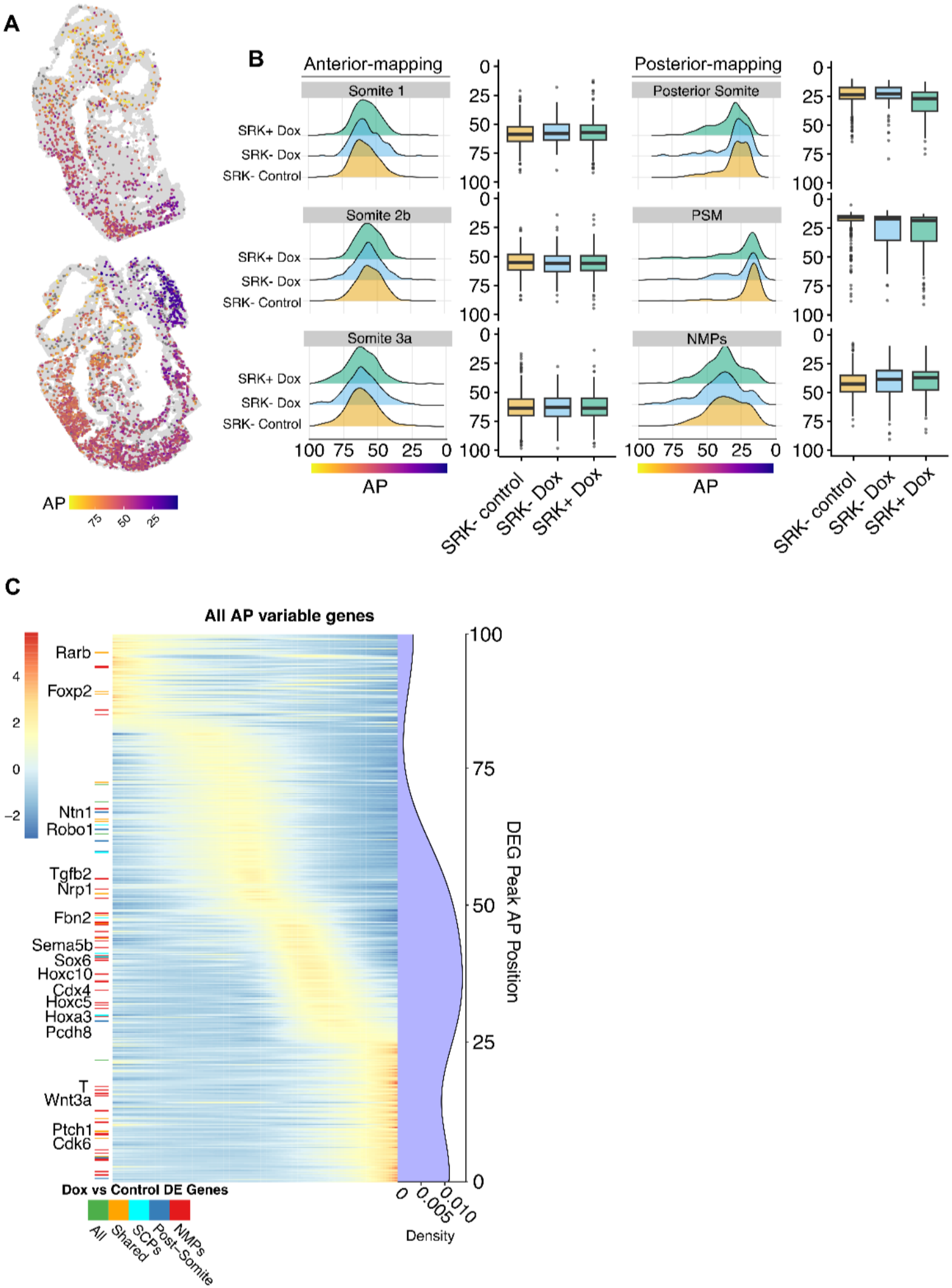
Spatial inference reveals LINC complex-dependent dysregulation of genes associated with the embryonic posterior. **(A)** Representative gastruloid spatial embeddings on two seqFISH embryos coloured by anteroposterior (AP) position. **(B)** Ridge plots (left) and box plots (right) showing the AP distribution of anterior-mapping (Somite 1, Somite 2b, Somite 3a) and posterior-mapping (Posterior Somite, PSM, NMPs) populations across SRK-positive (SRK+) DOX, SRK-negative (SRK-) DOX, and SRK-negative (SRK-) control conditions. **(C)** Heatmap of all AP-variable genes, ordered by their peak expression position along the anterior-posterior axis. Colour scale represents normalised expression from blue (low) to red (high). Significant DEGs (+DOX vs Control) are annotated on the left and coloured by cluster of origin (All, Shared, specific to SCPs, NMPs or Posterior Somite). Right: Density plot depicting accumulation of identified DEGs at the inferred embryonic posterior (right).

To distinguish between cell-autonomous versus non-autonomous effects within our dataset, we mapped reads to a custom genome containing the SRK sequence and compared SRK-positive vs SRK-negative cells in DOX-induced gastruloids. SRK-positive cells were identified as any cell with >0 reads mapping to the exogenous locus. Strikingly, we found that NMPs, SCPs and epiblast cells were all significantly depleted for SRK-positive cells (**Figure 3B, Figure S6E-F**), despite SCPs and epiblast cells being enriched in induced gastruloids. We also noted an accumulation of SRK-positive cells in somitic clusters, despite the negligible change in their overall abundance between treatment conditions. Taken together, our data suggest both cell-autonomous and non-autonomous effects contribute to altered fate allocation at the tissue scale, ultimately leading to overall depletion of the NMP and mesodermal compartments with a bias towards neural progenitor specification.

We next examined altered cell fate allocation in our data. To confirm the depletion of NMP and PSM cell states previously observed by IF, we generated compound expression scores of known markers of each state (**Figure 3C**). Conversely, a similar scoring of canonical SCP markers revealed a minor increase in induced samples. Interestingly, these changes were not restricted to SRK-positive cells alone but were also observed in SRK-negative cells. This may reflect technical limitations in detection of the SRK transcript, or cell non-autonomous effects of widespread SRK induction which limit differentiation trajectories within the affected tissue. Pseudotime analysis corroborated changes in fate allocation observed in the SRK samples, identifying mixed effects along the mesodermal trajectory. We observed marked control-specific enrichment at intermediate pseudotime values corresponding to NMP and PSM states, while the later portion of the trajectory displayed a mix of SRK and control enrichment (**Figure 3D**). In contrast, the neural trajectory showed a similar control enrichment at NMP-specific values but strong SRK enrichment at greater pseudotime values corresponding to SCP fate (**Figure 3D**). These data are consistent with our previous immunofluorescence data and suggest that, in SRK-positive tissues, altered cell fate allocation preferentially generates SCP lineages at the expense of PSM in SRK-positive tissues.

### Impaired nuclear mechanotransduction leads to dysregulation of cell signalling

To investigate the transcriptional targets underlying altered fate allocation, we identified differentially expressed genes (DEGs) across cell type clusters corresponding to NMPs, posterior somite and SCPs (**Figure 3E**) and conducted STRINGdb protein-protein interaction analysis (**Figure S8**) (Szklarczyk et al. 2025). Within the NMP cluster, SRK induction downregulated the posterior progenitor programme, including WNT-dependent genes *T*, *Cdx2*, *Cdx4* and *Hoxc10* alongside canonical WNT ligands and direct targets (*Wnt3a*, *Rspo3*, *Axin2*, *Nkd1*) (**Figure 3E-F, Figure S8**). Components of non-canonical WNT/PCP signalling required for convergent extension (*Ptk7*, *Gpc4*) were likewise reduced, as were genes associated with the NOTCH pathway (*Jag1* in NMPs, *Notch1* and *Notch2* in posterior somite) and the FGF/ERK pathway (*Fgf17, Spry4* in NMPs). Conversely, the most highly connected upregulated genes comprised lateral identity regulators, including the TALE cofactors *Meis1*, *Meis2* and *Pbx3*, the nuclear receptors *Nr2f1*, *Nr2f2* and *Rarb*, and *Tshz1-3*, *Foxp1/2*, *Dach1* and *Eya1* (**Figure 3F**). SRK induction therefore not only disrupts WNT, FGF/ERK and Notch signalling pathways, which are associated with the gene regulatory expression programmes of NMPs and posterior somite, but shifts these cell clusters toward laterally biased programmes. Moreover, directional gene ontology analysis using ENRICHR revealed enrichment of terms relating to anteroposterior axis specification, pattern specification and morphogenesis, further supporting the existence of a relationship between SRK induction and morphogenetic gene programmes (**Figure S6G-I**).

Given the signalling regulators identified in both DEG and STRINGdb analysis, we next attempted to infer if SRK induction disrupted the pathways necessary to establish the embryonic posterior (McNamara et al. 2024; Jin, Plikus, and Nie 2025). We profiled signalling interactions between cell populations in our scRNA-seq data using CellChat v2 (**Figure S9A**) (Jin, Plikus, and Nie 2025). Profiling overall signalling strength between clusters identified the greatest changes in signalling strength between conditions in posterior somite, NMPs and SCPs (**Figure S9B**). Pathway-specific analysis implicated defects in NCAM and CDH pathways in NMPs, while Notch signalling was also impacted in the posterior somite cluster (**Figure S9C**). Interestingly, we saw enrichment of Midkine (MK) signaling across all tested clusters. MK signal activation is linked to altered ERK and integrin signalling and is transcriptionally dependent on upstream retinoic acid activation; these are all pathways known to play key roles in posterior specification during anteroposterior axis establishment. Taken together, these data suggest that SRK induction leads to widespread disruption of the signalling pathways critical to axial elongation.

### Impaired nuclear mechanotransduction leads to dysregulation of genes associated with the embryonic posterior

To validate the strong association between our DEGs and anteroposterior patterning, we next leveraged a mosaic integration approach to project our gastruloid data onto a spatiotemporal atlas of mouse gastrulation and early organogenesis (Harland et al. 2025; Ghazanfar, Guibentif, and Marioni 2024). To assess the effect of SRK induction on embryonic patterning, we used the shared gastruloid-embryo latent space to impute anteroposterior coordinates onto query cells based on their nearest neighbours (**Figure S7E, Figure S10A**). We subsequently assessed the anteroposterior distribution of SRK-induced cells and their uninduced counterparts in each annotated cluster. Remarkably, while more anterior-mapping clusters (somites 1-3) displayed minimal changes in anteroposterior distribution, more posterior-mapping tissue compartments (NMPs, PSM and posterior somite) showed distinct anterior biases (**Figure S10B**), suggesting a transcriptomic signature associated with more anterior embryonic positioning. Assessment of the anteroposterior distribution of previously identified DEGs showed an accumulation of DEG burden at the imputed posterior, further corroborating the effect of transcriptional dysregulation during elongation (**Figure S10C**). In summary, these data support a model in which altered cell fate allocation driven by SRK induction in gastruloids leads to disrupted tissue morphogenesis at the developing posterior of the embryo.

### Transcriptional dysregulation related to changes in histone marks

The transcriptional and cell signalling changes described above led us to question how loss of LINC function was modulating gene expression and whether there was support for LINC complex-dependent changes in chromatin state given that nuclear mechanotransduction has been shown to modulate the deposition of the repressive histone marks H3K27me3 and H3K9me3 in other cell types (Le et al. 2016; Nava et al. 2020; Hamouda et al. 2025; Mierke 2026). Moreover, our LINC complex-dependent DEGs included genes associated with the Polycomb repressive complex 1/2 (PRC1/2) and chromatin repression, including *Jarid2*, *Chd3* and *Pcgf5* (**Figure S8**). We therefore hypothesised that reducing force transmission to the nucleus through SRK induction would alter chromatin state in the elongating posterior. To test this, we quantified the deposition of repressive H3K9me3 and H3K27me3 histone marks along the anteroposterior axis of control and SRK-induced gastruloids and discovered a loss of both histone marks particularly at the posterior end of the gastruloid (**Figure 4A-C**). This posterior-specific LINC complex-dependent reorganisation of heterochromatin in the gastruloids provided support for a mechanism through which impaired nuclear mechanotransduction could selectively disrupt the transcriptional programmes of mechanosensitive cell populations, including NMPs and the NMP-derived mesodermal lineages identified in our single-cell analyses (**Figure 3**).

**Figure 4.**
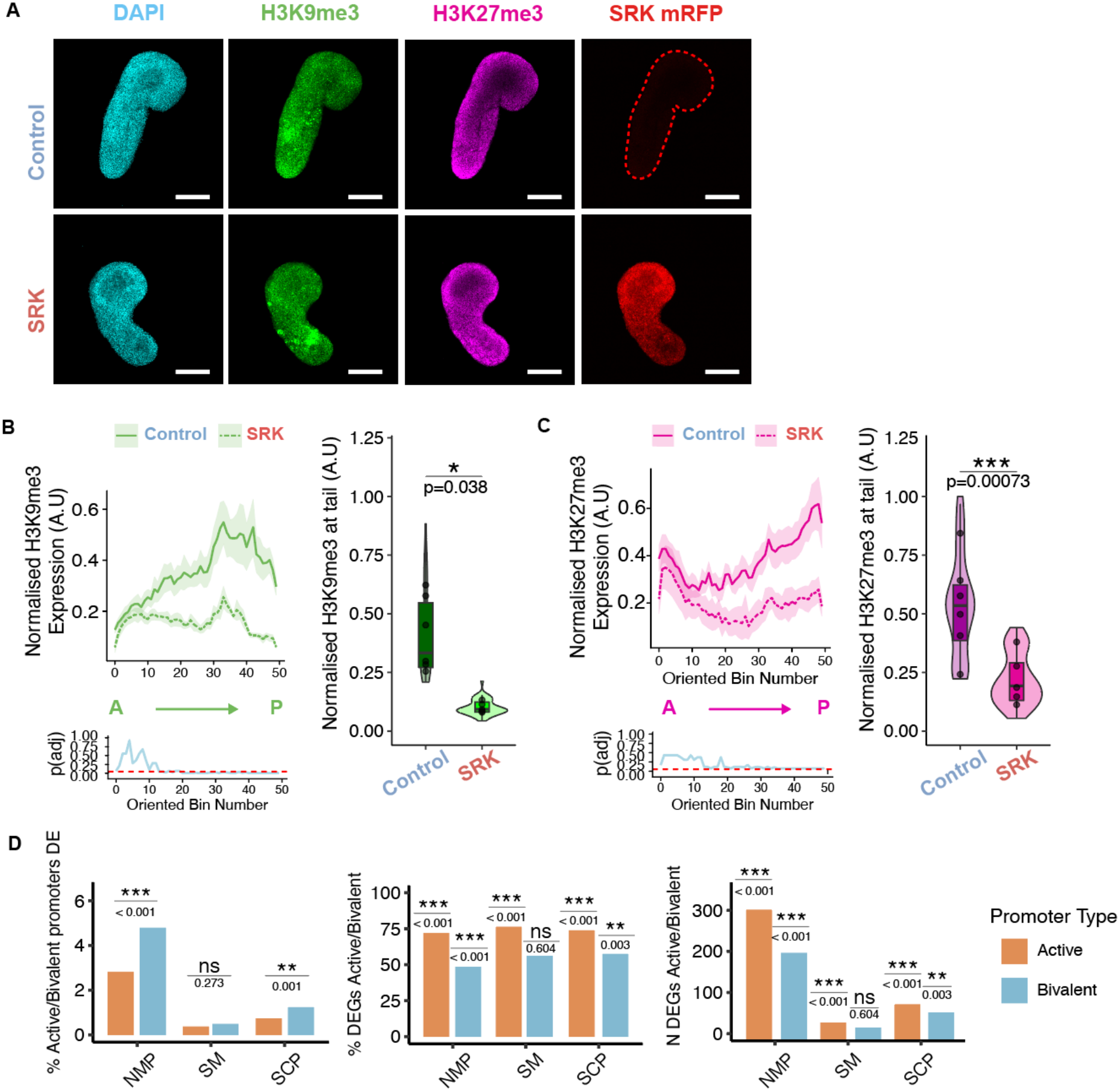
Nucleo-cytoskeletal decoupling disrupts histone mark deposition and impacts bivalent promoters at the posterior. **(A)** Representative confocal Z-projections of control and SRK gastruloids stained for DAPI (cyan), H3K9me3 (green), H3K27me3 (magenta), and SRK-mRFP (red). Scale bar, 100μm. **(B)** Spatial distribution of H3K27me3 expression along the anterior-posterior axis. Lower panel shows adjusted *p* values for bin-wise comparisons (red dashed line, significance threshold). *n* = 13 (Control), 15 (SRK) gastruloids from 3 independent differentiations. Two-tailed Wilcoxon rank-sum test with Benjamini-Hochberg adjustment. Ribbon is SEM. (Right) Violin plot depicting posterior H3K27me3 signal in each condition. *n* = 13 (Control), 15 (SRK) gastruloids from 3 independent differentiations. Two-tailed Wilcoxon rank-sum test. Overlaid box plots show median values (line), interquartile range (box) and data range excluding outliers. **(C)** Spatial distribution of H3K9me3 expression along the anterior-posterior axis. Lower panel shows adjusted *p* values for bin-wise comparisons (red dashed line, significance threshold). *n* = 13 (control), 15 (SRK) gastruloids from 3 independent differentiations. Two-tailed Wilcoxon rank-sum test with Benjamini-Hochberg adjustment. Ribbon is SEM. (Right) Violin plot depicting posterior H3K9me3 signal in each condition. *n* = 13 (control), 15 (SRK) gastruloids from 3 independent differentiations. Two-tailed Wilcoxon rank-sum test. Overlaid box plots show median values (line), interquartile range (box) and data range excluding outliers. **(D)** Barcharts depicting proportion (left, middle) and number (right) of DEGs annotated as active/bivalent in PSM, SCP and NMP clusters. Lower plot shows percentage of total annotated promoters identified as active or bivalent in each cell type. Fisher’s exact test (left, middle), Wilcoxon rank sum (right).

H3K27me3 deposition is a key component in the regulation of promoter bivalency, a critical mechanism poising developmental genes for rapid activation of transcription (Bernstein et al. 2006; Azuara et al. 2006; Voigt, Tee, and Reinberg 2013), and so, to test whether depletion of the bivalent H3K27me3 mark might contribute to the cell fate specification defects observed upon SRK induction, we overlapped our DEGs with a published dataset of active and bivalent promoters at various stages of posterior cell fate specification (Wurmser et al. 2026). Strikingly, we found that DEGs in SCP, SM and NMP clusters were all enriched for genes with bivalent promoters (H3K27me3 + H3K4me1) over active promoters (H3K4me1 alone; **Figure 4D**), with NMPs carrying the greatest magnitude of enrichment. Moreover, in NMPs, DEGs containing bivalent promoters included genes associated with WNT/Notch signalling (*Wnt3a*, *Rspo3*, *Axin2*, *Nkd1, T, Cdx2, Cdx4, Hoxc10, Jag1)*, suggesting that establishment of bivalency at these genes may play an important role in their timely activation during axial elongation. Taken together, our results suggest that LINC complex-decoupling disproportionately affects gene programmes spatially confined to the nascent embryonic posterior, through disruption of gene expression governed by bivalent promoters.

## Discussion

Our results establish LINC complex-mediated nucleo-cytoskeletal coupling as a crucial regulator of gastruloid axial elongation (**Figure 1**, **Figure 5**). Recent studies point to posterior-directed cell flows during the 72-hour post-aggregation window as a key driver of axial elongation: while these flows may be organised by spatial differences in tissue mechanics along the anteroposterior axis, they are maintained by cell populations specified at the tissue poles by the flow itself (Hashmi et al. 2022; Gsell et al. 2025). Elongation requires a sustained supply of NMPs, in which T/BRA appears to be the main driver of extension: *T/Bra* suppression decelerates axis extension within hours, whereas the effect of *Sox2* depletion is more delayed (Binagui-Casas et al. 2026). Our finding that LINC complex decoupling disrupts tissue flow, T/BRA expression and maintenance/specification of the posterior SOX2+ T/BRA+ NMP population is consistent with this reciprocal relationship and with the loss of elongation we observe in LINC complex decoupled conditions (**Figure 1-3**). How LINC complex decoupling leads to such disruption may be related to the recent observation of supracellular actin enrichment at the posterior pole, proposed to constrain uniform cell division to drive elongation (Trani-Bustos et al. 2025). Because the LINC complex physically links the nucleus to the cytoskeleton, and through the supracellular actin to neighbouring cells, the LINC complex may allow cells both to transmit and to sense mechanical forces across the tissue. It is thus well placed to coordinate cell flows with maintenance of the NMP pool in response to the mechanical environment. Consistent with this model, LINC complex decoupling perturbs actin organisation (**Figure S4**) and disrupts pathways linked to cell adhesion (**Figure S9**). Notably, it does not reduce net cell division rates within the gastruloid (**Figure S3**), suggesting that elongation fails because cells are no longer directed along the axis, rather than because less growth occurs overall.

**Figure 5.**
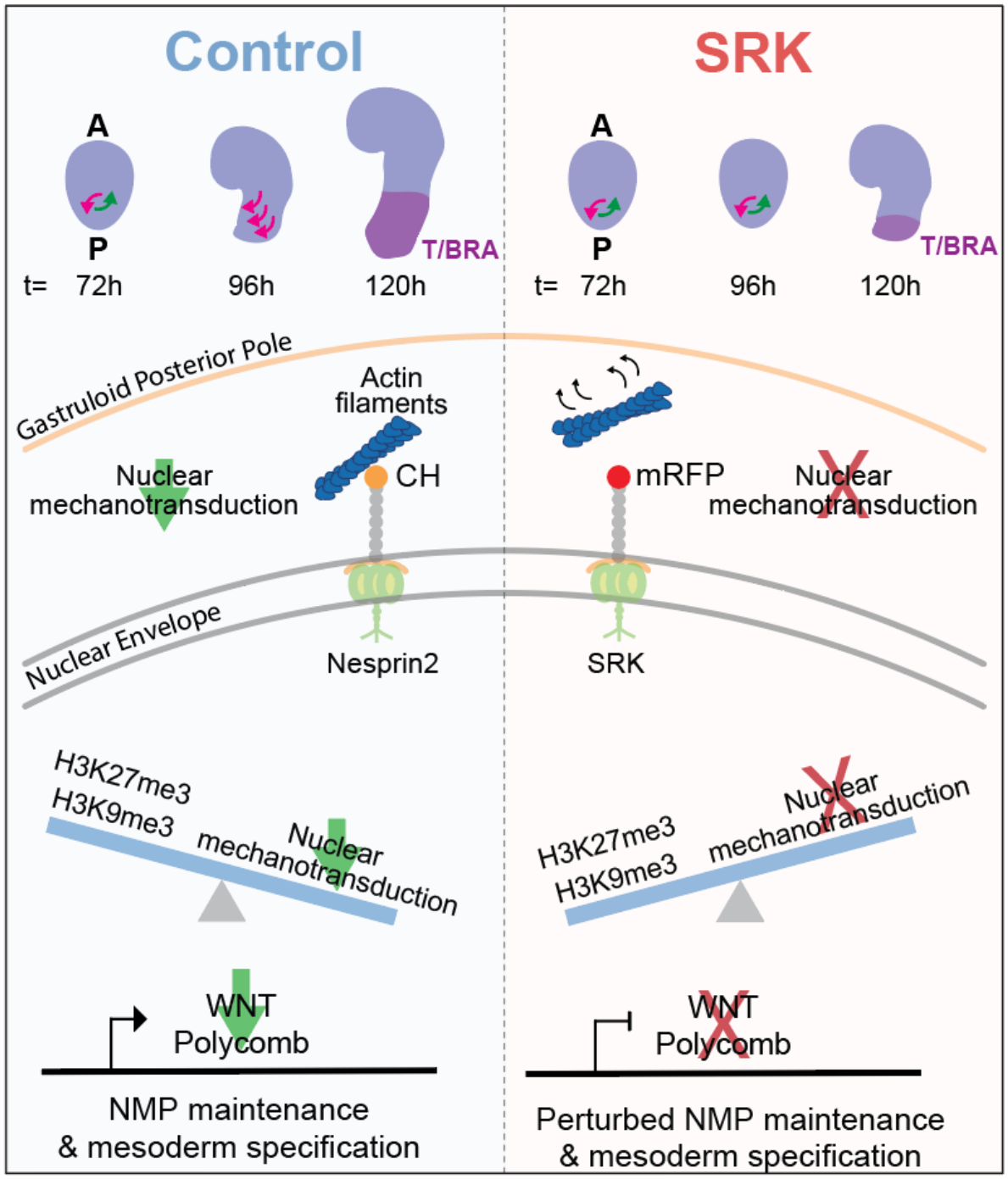
Proposed model: Disrupted nuclear mechanotransduction reduces the NMP pool during axial elongation. In control gastruloids (left), actin-generated forces are transmitted across the nuclear envelope by intact LINC complexes, in which the calponin-homology (CH) domain of Nesprin2 engages the cytoskeleton. At the posterior pole, this mechanical input accompanies a repressive chromatin landscape marked by H3K27me3 and H3K9me3. WNT- and Polycomb-associated programmes sustain the SOX2+ T/BRA+ NMP progenitor pool, supporting continued mesoderm production and progressive extension of the T/BRA+ posterior domain between 72 and 120 h. Doxycycline-induced expression of SRK (right), a truncated Nesprin2 that retains the KASH domain but lacks the actin-binding CH domain, outcompetes endogenous nesprins at the nuclear envelope and uncouples the nucleus from the cytoskeleton. Both repressive marks are reduced, WNT- and Polycomb-associated programmes are perturbed, and the NMP progenitor pool is depleted, resulting in a contracted T/BRA+ domain and impaired axial elongation.

The specific loss of the posterior NMP population raises the question of whether LINC complex-dependent coupling acts across the whole tissue or only in specific cell populations. Our transcriptomic analyses suggest the latter: LINC complex-mediated nucleo-cytoskeletal coupling appears to be a cell type-specific requirement during axial elongation, disrupting populations confined to the posterior, rather than a general property of the tissue as a whole (**Figure 3**). While our previous study revealed a temporal window during pluripotent stem cell differentiation in which cells are sensitive to LINC complex-mediated mechanical cues (Hamouda et al. 2025), here we show that disrupting the LINC complex selectively reduced the proportions of specific cell types during the differentiation trajectory, reducing the proportions of NMP and PSM cells, while increasing the proportion of SCPs (**Figure 3**). Since NMPs differentiate into both SCPs and PSM (Brown and Storey 2000; Tzouanacou et al. 2009; Henrique et al. 2015; Attardi et al. 2018), it is perhaps unexpected that a reduction in NMPs coincides with loss of PSM but not of SCPs. This suggests that the LINC complex may act both in maintaining intermediate progenitors, such as NMPs, and in in regulating the balance between different lineage outcomes during differentiation. This corroborates recent studies pointing to force-dependent regulation of mesoderm differentiation across a range of cell systems and organisms (Brunet et al. 2013; Ayad et al. 2026; Raffaelli et al. 2026). Such coupling may be most critical in the posterior NMP and nascent PSM pools because their spatial positioning within the gastruloid likely exposes these cells to both high mechanical demand and marked changes in tissue fluidity (Mongera et al. 2018; Benazeraf et al. 2010).

This cell type-specific dependency is consistent with mechanical cues modulating the FGF/ERK, WNT and NOTCH signalling pathways known to sustain NMPs and PSM (**Figure 3**) (Turner et al. 2014; Gouti et al. 2014; Jo et al. 2026; Boylan et al. 2020; Hubaud and Pourquie 2014). Recent studies highlight feedback between mechanical cues and the FGF/ERK or WNT/β-catenin signalling pathways (Hino et al. 2020; Ayad et al. 2026), raising the possibility that the LINC complex contributes across cell systems. The stronger effect of LINC complex decoupling on T/BRA than on SOX2 (**Figure 2**, **Figure 5**) is consistent with WNT-dependent T/BRA expression being a particularly mechanically sensitive node. Moreover, recent findings that WNT/PCP signals drive the convergent flows that break morphological symmetry during axial elongation (Daga et al. 2026) are consistent with our observation that LINC complex decoupling reduces both WNT/PCP signalling (**Figure 3F**) and coordinated radial flows (**Figure 1I**). Together, these findings support a model in which LINC complex-mediated mechanotransduction produces cell type-specific changes in cell signalling and, therefore, in gene expression and cell state.

Cell signalling is unlikely to fully account for the response, however, because LINC complex decoupling also changes chromatin state. Here, we observe a loss of repressive H3K27me3 histone marks at the posterior pole of the gastruloid (**Figure 4A-C**), consistent with our previous finding that LINC complex disruption lowers H3K27me3 levels and activation of the *Sox1* gene (Hamouda et al. 2025). Mechanical forces have also been reported to sustain H3K27me3-mediated silencing in epidermal stem cells, with disruption causing precocious lineage commitment and failed morphogenesis (Le et al. 2016). Perturbation of Polycomb repressive complexes responsible for deposition of the H3K27me3 marks is alone sufficient for a comparable phenotype, with recent studies showing comparable loss of T/BRA expression and anteriorisation of gastruloids following loss of PRC1 and PRC2 (Kokity et al. 2024; Lee et al. 2026). Moreover, bivalent genes are disproportionately represented among LINC complex-responsive genes (**Figure 4D**). These include key dysregulated cell signalling factors, such as *Wnt3a,* but also transcription factors required for NMP maintenance and differentiation such as *T/Bra* and *Cdx2/4* (Blassberg et al. 2022; Metzis et al. 2018; Wurmser et al. 2026), suggesting that the LINC complex acts beyond control of cell signalling alone. Together, our findings are consistent with a model in which nucleo-cytoskeletal coupling across the nuclear envelope helps maintain bivalent histone marks at developmental loci, so that decoupling destabilises the poised state that keeps NMPs bipotent and disrupts the timely upregulation of bivalent genes during axial elongation **(Figure 5)**. The nuclear envelope therefore acts as a mechanosensitive checkpoint that couples tissue-scale force to chromatin state and cell signalling during axial elongation, with the progenitor pool representing a point of integration for both mechanical and biochemical signals. Altogether, our work uncovers a cell type specific mechanism for coupling nuclear mechanotransduction to fate specification - with broad implications across developmental systems.

## Limitations of the study

Several limitations qualify these conclusions. Firstly, we lack a direct measure of LINC complex-mediated tension. Although FRET-based sensors of LINC complex-mediated tension have previously been implemented in 2D cell culture systems (Arsenovic et al. 2016; Dejardin et al. 2020; Carley et al. 2021), we were unable to directly measure this tension in gastruloids due to technical limitations associated with imaging FRET tension sensors in 3D tissue. Therefore, any changes in nuclear forces along the major axis that may underlie the effects of LINC complex-decoupling remain undefined. Secondly, the detection of SRK-positive cells in our scRNA-seq data is subject to inaccuracies due to dropout. As such, proportional measurements of SRK-positive cell distribution and pseudotime analysis are likely partially confounded by underdetection of SRK-expressing cells. Thirdly, SRK expression is a well-established tool for nucleo-cytoskeletal decoupling (Lombardi et al. 2011) but it displaces all KASH-domain nesprins rather than nesprin-2 alone, so our perturbation is not isoform-specific. Finally, although gastruloids provide a good model system for studying how cell fate transitions are coupled to morphogenesis, we must be cautious about extrapolating our findings to the embryo. Gastruloids lack extraembryonic tissues and the associated signalling, and so do not fully recapitulate the mechanical and morphogenetic context of the embryo.

## Methods

### Plasmids used

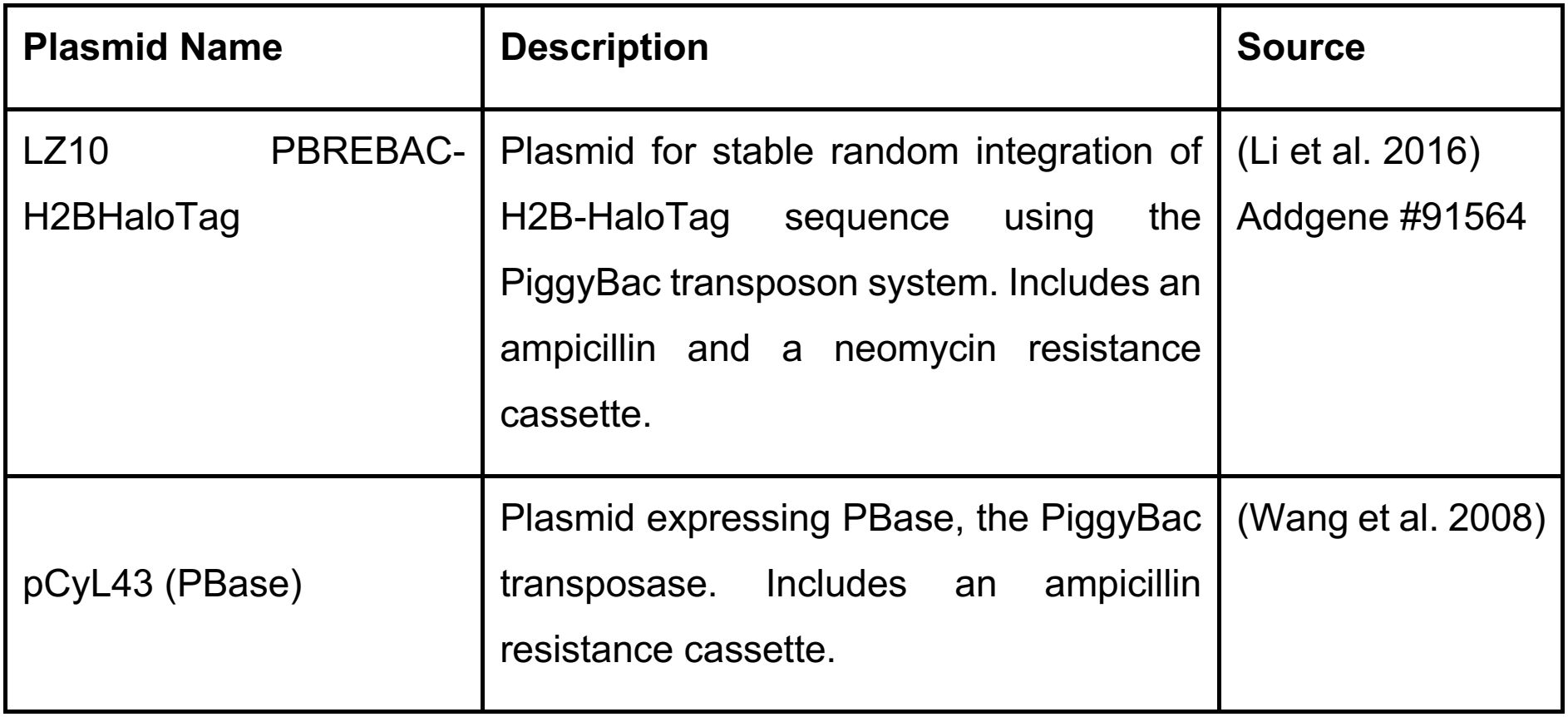

| **Plasmid Name** | **Description** | **Source** |
|---|---|---|
| LZ10 PBREBAC-H2BHaloTag | Plasmid for stable random integration of H2B-HaloTag sequence using the PiggyBac transposon system. Includes an ampicillin and a neomycin resistance cassette. | (Li et al. 2016)<br>Addgene #91564 |
| pCyL43 (PBase) | Plasmid expressing PBase, the PiggyBac transposase. Includes an ampicillin resistance cassette. | (Wang et al. 2008) |

### Mouse embryonic stem cell (mESC) lines

| **Name in manuscript** | **Description** | **Source** |
|---|---|---|
| ES-E14tg2a | wild-type ES cell-line derived from a male mouse strain 12910la | (Hooper et al. 1987) |
| ES-E14tg2a DN-SR-KASH | ES-E14tg2a-derived cell line with doxycycline-inducible expression of dominant negative SR-KASH (DN-SR-KASH), to disrupt LINC complex-mediated nucleo-cytoskeletal coupling | (Hamouda et al. 2025) |
| ES-E14tg2a DN-SR-KASH H2B-halo | ES-E14tg2a-derived embryonic stem cell line with doxycycline-inducible expression of dominant negative SR-KASH (DN-SR-KASH) and constitutive H2B-Halo expression for fluorescent labelling of chromatin | This study |

### Sequencing datasets

Sequencing datasets will be deposited online.

### Software

***Data collection***

ImageJ software^4,5^

***Data analysis – imaging***

Python (v3.11)

CellPose (v4.1.0)

uSegment3D (v0.1.6)

***Data analysis - sequencing***

Trailmaker (v1.5.0)

Seurat (v5)

R software (version 4.4.0)

RStudio

### Cell culture

Mouse Embryonic Stem Cells (mESCs; E14, DN-SR-KASH-e14, DN-SR-KASH-e14 H2Bhalo) were cultured in 2iLIF media on 0.2% gelatin (Sigma-Aldrich, G1890, USA) coated plates. Cells were passaged using 500uL of Accutase to cover the surface of the 6 well plate (Biolegend, 423201, USA) for 4 minutes at 37°C, followed by addition of phosphate-buffered saline (PBS, D8537, Sigma Aldrich) and gentle pipetting to ensure single cell suspension. Cells were cultured at 37°C with 7% CO2. Uninduced conditions were used as controls.

N2B27 was prepared using 1:1 mixture of neurobasal medium (Gibco, 21103-049, USA) with 1:50 of B27 supplement (Gibco, 17504-044) and DMEM/F-12 (Gibco, 21331-020) with 1:100 of N2 (prepared in house), 0.2 mM L-glutamine (Life Tech, 25030-081, USA) and 0.1 mM of 2-mercaptoethanol (prepared in house). To make 2i-LIF media, 1 μM of PD0325901, 3 μM of CHIRON and 10 ng/mL of mouse Leukaemia Inhibitory Factor (mLIF) are added to N2B27.

### Cell line generation

To track nuclei, a stable H2B-HaloTag cell line was generated by transfecting SRK with an LZ10 PBREBAC-H2BHaloTag plasmid encoding the H2B-HaloTag fusion construct. Successfully integrated cells were selected using 2 µg/mL puromycin for 10 days, and monoclonal populations were isolated via colony picking. To validate that picked colonies were exhibiting uniform nuclear expression, we performed live-cell imaging. Cells were incubated with 50 nM of HaloTag ligand JFX_552_ in pre-warmed culture medium at 37°C for 30 minutes. Unbound ligand was removed by washing the cells two times with PBS and one time with pre-warmed medium, followed by a 30-minute incubation at 37°C to allow any remaining free dye to diffuse out of the cells.

### Gastruloids

Gastruloids were generated as previously reported (Beccari et al. 2018), with some minor modifications. Briefly, mESCs were dissociated into single cells with Accutase as previously described. Following centrifugation, the supernatant was aspirated and cells were resuspended in pre-warmed N2B27 media to be counted using a cell counting chamber (SLS, 390497) After centrifugation for 5 minutes at 300g, the pellet was resuspended with N2B27 to make a final concentration of 4000 cells/mL. 250 cells (40 uL) were seeded per well in a U-bottomed 96-well plate (CellSTAR Sigma-Aldrich, M3562-60EA) and cultured for 48 hours at 37°C with 7% CO2. After the first 24 hours, the plate was gently agitated to prevent adherence to the bottom. At 48 hours, 150 μL of 3 μM CHIRON in N2B27 was added to each well. At 72 hours, 135 μL was removed and 150 μL of pre-warmed N2B27 was added and incubated in 37°C with 7% CO2 until fixation at 120 hours.

### Immunofluorescence

Gastruloids were fixed based on (Veenvliet et al. 2020), with some minor modifications. First, 150 μL of medium was carefully removed from each well of the 96-well plate, followed by addition of 150 μL of 4% PFA per well to fix for 1 hour at 4°C on a rocker. After fixation, 150 μL of PFA was removed from each well and gastruloids were washed three times in PBS. Gastruloids were permeabilised and blocked in blocking solution (BS; PBS + 0.5% Triton X-100 (PBST) + 10% donkey serum) overnight at 4°C. Gastruloids were then manually picked using a cut P1000 pipette tip and transferred into a 4-well plate (Thermo Scientific, 175760) and left to sediment for 5 minutes at room temperature. Gastruloids were incubated with 250uL of primary antibodies diluted in BS for 48 hours at 4°C, followed by three 30-minute washes in BS and then in PBST. Secondary antibodies in BS solution and DAPI (1:1000) were added to gastruloids and incubated overnight at 4°C. Gastruloids were washed three times in BS and PBST for 30 minutes each. For imaging, individual gastruloids were embedded into 1 mL of 1% low-melting point agarose, followed by addition of 1 mL of PBS to prevent drying, and imaged immediately.

### Primary Antibodies for immunofluorescence

| **Antigen** | **Dilution** | **Host** | **Manufacturer** | **Cat #** | **LOT #** |
|---|---|---|---|---|---|
| SOX2 | 1:200 | Rat | eBioscience, UK | 14-9811-82 | 2781641 |
| T/BRA | 1:100 | Goat | R&D, USA | AF2085 | KQP0719121 |
| H3K27me3 | 1:500 | Rabbit | Cell Signalling Technologies | 9733 | 27 |
| H3K9me3 | 1:500 | Mouse | Cell Signalling Technologies | 5327 | 1 |
| pH3 | 1:500 | Rabbit | Cell Signalling Technologies | 9701 | 19 |
| Ki67 | 1:500 | Mouse | Invitrogen | 52 | 3161289 |
| Alpha-Tubulin | 1:500 | Mouse | Proteintech | 66031-1-Ig | 10028345 |
| Phalloidin 647 | 1:250 | NA | Invitrogen | A22287 | 2101947 |

### Secondary Antibodies for immunofluorescence

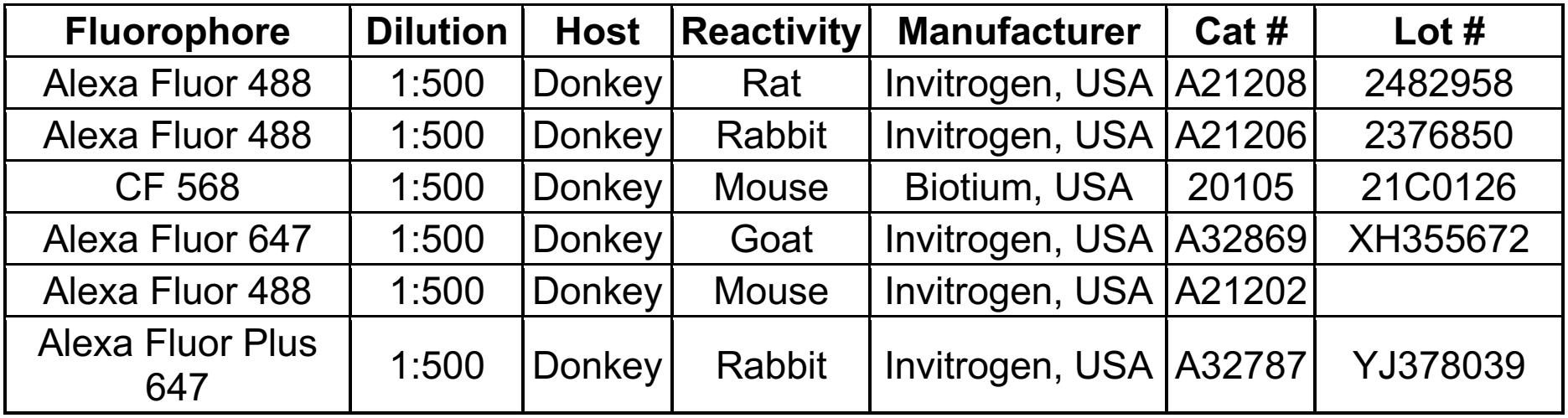

### Confocal Microscopy

Confocal imaging was performed on a Leica STELLARIS 5 confocal microscope (Leica Microsystems) equipped with a HC PL APO CS2 63×/1.20 water-immersion objective (for DAPI/mRFP samples) or a HC PL APO CS2 10×/0.40 dry objective (for immunostained samples), using LAS X software (v4.9.1.30715). Fluorophores were excited using a 405 nm diode laser (DAPI) and the appropriate lines of a pulsed white light laser (Alexa 488, Alexa 647, mRFP), and signals were collected sequentially with HyD S detectors in photon-counting mode. Images were acquired at 1024 × 1024 pixels, with a pinhole of ∼1.0 Airy unit, as multi-plane z-stacks.

**Table 1:** Acquisition-Level Settings (one row per imaging session)

| Staining / Session | Objective | NA / Immersion | Pixel size (XY) | Field of view | Z-step | Pinhole |
|---|---|---|---|---|---|---|
| DAPI / mRFP | HC PL APO CS2 63x/1.20 WATER | 1.20 / Water (RI 1.33) | 0.18 µm/px | 184.52 × 184.52 µm | 0.36 µm | 111.4 µm (~1.0 AU) |
| pH3 / Ki67 | HC PL APO CS2 10x/0.40 DRY | 0.40 / Dry (RI 1.0) | 1.14 µm/px | 1162.5 × 1162.5 µm | 2.5 µm | 53 µm (~1.0 AU) |
| H3K27me3 / H3K9me3 |  |  |  |  |  |  |
| SOX2 / T/BRA |  |  |  |  |  |  |
| α-tubulin / Phalloidin |  |  |  | 1168.18 × 1168.18 µm |  |  |

**Table 2:** Channel-Level Settings (one row per fluorophore, grouped by session)

| Session | Target | Fluorophore | Excitation intensity | Detector | Detector gain | Emission window | Line averaging |
|---|---|---|---|---|---|---|---|
| SOX2 / T/BRA | Nuclei | DAPI | 29.32 % | HyD S1 | 2.5 | 410–460 nm | 2× |
|  | SOX2 | Alexa 488 | 62.01 % | HyD S2 | 93.4 | 510–538 nm | 2× |
|  | T/BRA | Alexa 647 | 36.85 % | HyD S4 | 52.8 | 665–753 nm | 2× |
|  | SRK mRFP Reporter | mRFP | 90.61 % | HyD S3 | 60 | 571–615 nm | 2× |
| DAPI / mRFP | Nuclei | DAPI | 29.32 % | HyD S1 | 3.28 | 410-460 nm | 3× |
|  | SRK mRFP Reporter | mRFP | 90.61 % | HyD S3 | 60.02 | 571-615 nm | 2× |
| pH3 / Ki67 | Nuclei | DAPI | 29.32 % | HyD S1 | 2.5 | 410-460 nm | 2× |
|  | pH3 | Alexa 488 | 10.35 % | HyD S2 | 20.8 | 510-538 nm | 3× |
|  | Ki67 | Alexa 647 | 8.28 % | HyD S4 | 10.5 | 665-753 nm | 3× |
|  | SRK mRFP Reporter | mRFP | 90.61 % | HyD S3 | 60 | 571-615 nm | 2× |
| H3K27me3 / H3K9me3 | Nuclei | DAPI | 18.19 % | HyD S2 | 17.7 | 425-488 nm | 2× |
|  | H3K27me3 | Alexa 488 | 40.09 % | HyD S2 | 40 | 517-560 nm | 2× |
|  | H3K9me3 | Alexa 647 | 29.27 % | HyD S3 | 30.3 | 666-706 nm | 2× |
|  | SRK mRFP Reporter | mRFP | 90.61 % | HyD S2 | 2.5 | 579-631 nm | 2× |
| α-tubulin / phalloidin | Nuclei | DAPI | 11.26 % | HyD S1 | 12 | 410-460 nm | 2× |
|  | α-tubulin | Alexa 488 | 15.24 % | HyD S2 | 29.3 | 510-538 nm | 3× |
|  | Phalloidin | Alexa 647 | 50.10 % | HyD S4 | 65.1 | 665-753 nm | 3× |
|  | SRK mRFP Reporter | mRFP | 90.61 % | HyD S3 | 60 | 571-615 nm | 2× |

### Widefield Microscopy

Gastruloid development was imaged using a Nikon Eclipse Ti-E inverted bright-field microscope equipped with a motorized stage, an Orca Flash 4.0 camera, a Lumencor SPECTRA X Light Engine with internal 391/22 nm, 475/28 nm, 555/28 nm, and 635/22nm excitation filters and a humidified incubation chamber (5% CO2, 37 °C).

### Light-sheet microscopy

Live light-sheet images of gastruloid development were acquired on an open-top Viventis LS2-live dual-illumination dual-objective light sheet microscope equipped with two 16x water-immersion lenses (Moos et al. 2024). Prior to live imaging, H2B-halo:SRK gastruloids were incubated for 30 minutes in culture media supplemented with 200nM JFX-646 in the dark at 37°C. Gastruloids were then washed with PBS and N2B27 for 30 minutes each at 37°C to remove unbound dye before transfer to a falcon tube containing fresh culture media. For imaging, 72h gastruloids were transferred to Teflon micro-wells within imaging chambers filled with N2B27 + 1:1000 penicillin-streptomycin. Z-stacks of H2B-halo and SRK signal were acquired every 10 minutes for 16-20h at 2 µm axial resolution. Chamber temperature and CO_2_ concentration were maintained at 37°C and 7% respectively throughout the experiments.

### Gastruloids: Quantitative immunofluorescence data analysis

Z-stacked gastruloid images were mean projected and segmented for analysis of marker expression along the major axis using a custom python (3.11) pipeline. Briefly, the DAPI channel was first smoothed with a gaussian filter (radius 3-8 µm). The smoothed image was used to generate a mask of the gastruloid which was then passed to a hole-filling function to remove gaps. Fringe points along the border of the mask were then systematically tested to automatically identify the longest geodesic distance through the mask, with paths passing through the center of the mask weighted with a cost function such that they were favoured over peripheral paths. Once the best path was identified, it was divided into 50 equal segments, and pixels within the mask were assigned into bins dependent on their nearest path segment. The mean channel intensity in each bin was calculated for every channel, along with the number of pixels per bin. Morphological descriptors (area, aspect ratio, solidity, form factor, Feret’s diameter, compactness and major axis length) were extracted in parallel from the mask coordinates. Measurements were then imported to RStudio (4.4.0) and bin numbers aligned per sample relative to SOX2 expression based on a Pearson’s correlation. All channel expression values were normalised by subtracting the minimum mean value per biological replicate from each bin, and then dividing each value by the maximum value per replicate.

### Widefield Microscopy analysis

To locate each sample, tile scans of individual positions were performed on a 96-well plate (2×2) at 5X magnification. Once individual gastruloid positions had been recorded, single snapshots were taken with a 20X objective, capturing phase contrast and fluorescence images in the 561 channel. Images were acquired at 48h, 72h and 96h to follow the onset of axial elongation through time. A custom trained Cellpose model (Pachitariu and Stringer 2022; Serrano Nájera, Delahaye, and Steventon 2026) was used to detect gastruloid morphologies. For quantitative parameter extraction (area, elongation, circularity, shape index, midline length, etc.), Cellpose segmentations and original images were used as input into MOrgAna (Gritti et al. 2021). Finally, diagnostic visualization, data representation, and statistical analysis were performed in Rstudio.

### Particle image velocimetry analysis

Light sheet data were fused and compressed into HDF5 format for downstream analysis. Processed LSM data was analysed using a previously published pipeline to extract PIV flows and pseudotracks (Pereyra et al. 2021; Thielicke and Sonntag 2021; Serrano Nájera, Delahaye, and Steventon 2026) (Pereyra et al. 2021, Thielicke and Sonntag 2021, Serrano Nájera, Delahaye, and Steventon 2026). Briefly, velocity vectors were calculated by implementing the Quick-PIV package in 3D on our imaging data. The resulting velocity fields were then aggregated into pseudotracks for visualisation and downstream analysis. A custom R script was used to calculate displacement, velocity, speed variance, exploration extent and mean turn angle per track. Radial alignment and coherence was calculated based on the velocity vector of each pseudotrack relative to the centroid of the PIV cluster, obtained by taking the median geometric position of all points at each time frame. PCA clustering was performed on all extracted metrics after cross-correlation analysis, and top contributors to PC1 extracted using standard loading decomposition.

### scRNAseq sample preparation and analysis

#### Sample preparation

A P300 multichannel pipette was gently used to pipette up and down in order to gently dissociate 96 gastruloids per biological replicate at 120h. Single cells from the same 96 well-plate were then collected and pooled in a Lobind 1.5mL Eppendorf tube. Old media was removed after centrifugation.

Libraries for single-cell RNA sequencing of SRK-e14 gastruloid development were prepared using the Parse Biosciences cell fixation and Evercode whole-transcriptome v3 kit (ECFC3300, ECWT3300), according to the manufacturer’s protocol. Briefly, gastruloids were dissociated as described above, 1 million cells fixed and permeabilised using the Parse cell fixation kit (cat), divided into samples and count aliquots, and stored at −80°C until library preparation (<2 months). Count aliquots were thawed and counted the day prior to library preparation, with the resulting counts used to inform cell loading into the wells of the round 1 plate the following day. Upon thawing, samples were diluted and distributed into 48-wells of the round 1 plate (8,300 cells/well) for initial sample barcoding. Library prep was then carried out according to the manufacturer’s protocol. Final sublibraries were quantified using Qubit HS dsDNA kit and Tapestation 4200 HSD1000 to assess cDNA concentration and fragment size distribution. 7 of 8 sublibraries were found to have optimal dsDNA concentrations and size distributions, while 1 sublibrary (SL8) was of insufficient concentration to be quantified and as such was discarded from further analysis. Sublibraries were sequenced on a single lane of a Novaseq X to a target depth of 23,000 reads/cell, a 5% Phi-X spike-in was used to optimise library diversity.

#### scRNAseq *in-silico* analysis

##### Data processing and quality control

Raw FASTQ files generated from illumina sequencing were uploaded to and processed using the Trailmaker pipeline module (v1.5.0, Parse Biosciences). Sample-specific barcodes were demultiplexed using a custom script to allow separation of mouse samples before mapping to the respective custom reference genomes. Custom reference genomes (mm10-RFP) were generated by appending the bottom-strand sequence of the original mRFP sequence from the SRK plasmid to the FASTA file of the corresponding genome. A matching GTF (Gene Transfer Format) annotation was then added to the genome index downloaded from Ensembl. Reference genome mapping was performed in Trailmaker, and the filtered count matrices subsequently downloaded for downstream analysis in Seurat (v5). Background reads were removed by setting a minimum transcripts per cell threshold on a per sample basis (threshold range: 1227 to 2550 transcripts/cell). Dead or dying cells were removed by filtering barcodes with high mitochondrial content (>5%). Outliers in the distribution of number of genes vs number of transcripts were removed by fitting a spline regression model, while additionally any cell expressing less than 500 and more than 9000 features was also excluded from further processing. Cells with a high probability of being doublets were filtered out using the scDblFinder method with standard parameters (Germain et al. 2021).

#### Normalisation and clustering

Data were log normalised and the 3001 most highly variable genes selected (selection method ‘vst’) for scaling and principal component analysis. As RFP was identified within the 3001 HVGs, it was subsequently removed prior to scaling to eliminate bias due to SRK expression. The data were scaled and neighbour identification and clustering (Leiden algorithm) performed on the top 30 PCs, selected based on visual inspection of an elbow plot. A cluster resolution of 1.1 was selected for preliminary analysis. FindAllMarkers (min.pct = .25, logFC.threshold = 0.5) was used to identify cluster-specific markers for preliminary manual annotation. One cluster (1100 cells) was identified to have abnormally high mean feature counts, mixed marker expression, and poor mapping to the reference atlas (outlined below) and as such was excluded from further analysis.

#### Mouse data SRK-positive annotation and quantification

SRK-positive cells were identified as cells in the DOX-treated samples expressing >0 RFP transcripts (6397 cells, 76%). 153 SRK-expressing cells were identified in the control sample and excluded from further analysis.

#### Reference atlas integration

Gastruloid data were projected onto the extended spatiotemporal gastrulation atlas (Harland et al. 2025), using an adapted version of a previously published pipeline. Briefly, seqFISH, atlas and gastruloid-query cells were projected into a joint-embedding space using StabMAP mosaic integration (Ghazanfar, Guibentif, and Marioni 2024). This embedding was batch-corrected across modalities using reducedMNN (Haghverdi et al. 2018), and label-transfer performed on the integrated embedding space using both seqFISH and atlas datasets as a combined reference (uniform-fixed KNN, k=10). To identify putative spatial locations of gastruloid cells in the embryo, KNN was performed using only seqFISH cells as a reference and K = 1, the spatial coordinates of the nearest seqFISH cell identified in this manner were then assigned to the query cells. Anteroposterior and dorso-ventral (AP/DV) scores were imputed using the imputeEmbedding() function in StabMAP, with the mean of K=10 NN’s used to calculate query values. Query cells were then projected onto a UMAP structure of combined seqFISH/atlas cells for visualisation.

#### Differential abundance and SRK enrichment

Differential abundance testing was performed between treatment groups with MiloR (Dann et al. 2021), using biological replicate as a covariate. Briefly, a k-nearest neighbours graph was constructed (k=20) and used to build defined ‘neighbourhoods’ of cells in PCA space. Differential-abundance testing was then performed within each neighbourhood to assess treatment-specific enrichment. Neighbourhoods were considered to be significantly enriched if FDR-adjusted p < .05.

#### TF-scoring

To generate NMP and Meso scores, composite scores were computed per cell using the seurat AddModuleScore() function. The NMP and Meso gene sets consisted of *Cdx1, Cdx2, Cdx4, Sox2, T, Grsf1, Cystm1, Fgf8* and *T, Tbx6, Dll3, Hes7, Cited*, respectively. These genes were selected from (Edri et al. 2019).

#### Pseudotime Analysis

Pseudotime trajectories were calculated with Monocle 3 (Trapnell et al. 2014). A single root node was selected at a graph terminus within the primed/PGCLC cluster to order cells along the trajectory. To isolate Meso vs Neuro trajectories, termini in the SCP/Somitic were selected and cells assigned to each putative path using the choose_graph_segments() function, before reordering cells along each individual trajectory.

#### SRK-positive/negative differential gene expression

Seurat FindMarkers() was used to test for DEGs between treatment groups, using min.pct = 0 and the Wilcoxon test for significance. Bonferroni-corrected p-values <10^-4^ were considered significant.

#### Functional enrichment

DEGs for each cell population (identified as described above, pre-ranked by log2 fold change) were split into up- and downregulated gene sets (avg_log2FC > 0 and < 0, respectively) and analyzed separately for Gene Ontology term enrichment using g:Profiler (gprofiler2 R package, gost() function). Enrichment was performed against the *Mus musculus* genome with genes submitted as ordered queries (ranked by fold-change magnitude), restricting the statistical domain to annotated genes only (domain_scope = “annotated”). Significance was assessed at a threshold of 0.05 following false discovery rate (FDR) correction for multiple testing. Enriched terms were visualized as dot plots (top 10 categories per direction, by adjusted p-value) using enrichplot::dotplot, with up- and downregulated results shown side-by-side for each cell population. This procedure was applied uniformly across all annotated populations via a custom wrapper function.

#### Anteroposterior gene-expression correlation

To identify genes whose expression varied significantly along the imputed anteroposterior axis, the TradeSeq package was used to fit a generalised additive model to the expression values of each gene along the anteroposterior axis (Van den Berge et al. 2020). The associationtest() function was then used to identify anteroposterior-variable genes within the whole dataset. To assess if SRK-induction affected genes with a particular anteroposterior bias, anteroposterior-variable genes were ordered by peak expression and overlapped with DEGs between treatment groups identified using FindMarkers() (outlined above).

#### Signalling pathway inference

Signalling pathway inference was performed in CellChat v2 (Jin et al. 2024). Communication probabilities, pathways and clusterings were computed separately for DOX and control objects using the default parameters. Objects were then merged and differential communication patterns identified using the netAnalysis_signalingChanges_scatter() function. Cell types with net altered signalling patterns were identified by multiplying total incoming and outgoing signalling weights in individual conditions per cell type, then comparing between conditions after scaling by total interaction weight.

#### String network analysis

Protein-protein interaction networks were generated with STRING (v12.0, https://string-db.org) for genes differentially expressed in cell populations of interest following nuclear mechanics perturbation, with *Mus musculus* as the reference organism (Szklarczyk et al. 2025). Downregulated (adjusted *p* < 0.01, log₂ fold change < −0.5) and upregulated (adjusted *p* < 0.01, log₂ fold change > 0.5) genes were analysed separately. The full STRING network was used, in which edges represent both functional and physical protein associations. All available interaction sources were included (text mining, experiments, databases, co-expression, neighbourhood, gene fusion and co-occurrence), with a minimum required interaction score of 0.4 (medium confidence), and disconnected nodes were hidden. Nodes were coloured by functional category.

#### Bivalent promoter overlap

Histone-modification state of DEG promoters was inferred by overlapping ls with a published dataset of bivalent/active promoters in NMP-like/mesodermal and neural progenitors (cite AW). Fisher’s exact test was used to determine if the proportion of DEGs annotated as active/bivalent was significantly above that expected by chance, while a Chi^2 proportions test was used to determine if there were significantly more promoters of one kind differentially expressed within the full annotated set.

## Author contributions

**Conceptualisation:** GGA and SB. **Funding acquisition:** KJC, SB. **Project administration:** GGA and SB. **Supervision:** GGA, SB, BJS and AL. **Investigation:** (qIF) GGA, AJK, SR, CCZ and SJ. (scRNAseq) GGA, AJK and AAMW. (Live imaging) GGA, AJK, AAMW and ACY. **Formal Analysis:** (qIF) GGA and AJK. (scRNAseq) GGA and AJK. **Validation:** GGA, AJK and MJ. **Data curation**: GGA and AJK. **Visualisation:** GGA and AJK. **Resources:** (SRK H2Bhalo cell line) GGA and MJ. **Methodology:** No new methods used. **Software:** AJK. **Writing - original draft:** GGA, AJK and SB. **Writing – review & editing:** All authors.

## Acknowledgements

We thank all the members of the Basu lab for insightful and critical discussions. We thank Apolline Delahaye for guidance with the widefield microscope. We thank David Gaboriau and Volodymyr Nechyporuk-Zloy in the Imperial College London (ICL) Facility for Imaging by Light Microscopy (FILM) for training students/staff and assisting with experiments. We thank Fiona Watt and Javaid Iqbal in the ICL Department of Life Sciences (DoLS) for technical advice and support.

GGA and SB acknowledge funding from the UKRI Biotechnology and Biological Sciences Research Council (BB/W000423/1, BB/W000423/2). AK and AAMW were funded by the Wellcome Trust PhD programme in Stem Cell Biology and Medicine (224929/Z/22/Z). AL was funded by the UKRI MRC Senior Clinical Fellowship Award (MR/X006867/1). BJS acknowledges funding from the Wellcome Trust Discovery Award (225360_Z_22_Z).

## References

Al Jord, A., G. Letort, S. Chanet, F. C. Tsai, C. Antoniewski, A. Eichmuller, C. Da Silva, J. R. Huynh, N. S. Gov, R. Voituriez, M. E. Terret, and M. H. Verlhac. 2022. ‘Cytoplasmic forces functionally reorganize nuclear condensates in oocytes’, Nat Commun, 13: 5070.

Alam, S. G., Q. Zhang, N. Prasad, Y. Li, S. Chamala, R. Kuchibhotla, B. Kc, V. Aggarwal, S. Shrestha, A. L. Jones, S. E. Levy, K. J. Roux, J. A. Nickerson, and T. P. Lele. 2016. ‘The mammalian LINC complex regulates genome transcriptional responses to substrate rigidity’, Sci Rep, 6: 38063.

Almonacid, M., A. Al Jord, S. El-Hayek, A. Othmani, F. Coulpier, S. Lemoine, K. Miyamoto, R. Grosse, C. Klein, T. Piolot, P. Mailly, R. Voituriez, A. Genovesio, and M. H. Verlhac. 2019. ‘Active Fluctuations of the Nuclear Envelope Shape the Transcriptional Dynamics in Oocytes’, Dev Cell, 51: 145–57 e10.

Andreu, I., I. Granero-Moya, N. R. Chahare, K. Clein, M. Molina-Jordan, A. E. M. Beedle, A. Elosegui-Artola, J. F. Abenza, L. Rossetti, X. Trepat, B. Raveh, and P. Roca-Cusachs. 2022. ‘Mechanical force application to the nucleus regulates nucleocytoplasmic transport’, Nat Cell Biol, 24: 896–905.

Arsenovic, P. T., I. Ramachandran, K. Bathula, R. Zhu, J. D. Narang, N. A. Noll, C. A. Lemmon, G. G. Gundersen, and D. E. Conway. 2016. ‘Nesprin-2G, a Component of the Nuclear LINC Complex, Is Subject to Myosin-Dependent Tension’, Biophys J, 110: 34–43.

Attardi, A., T. Fulton, M. Florescu, G. Shah, L. Muresan, M. O. Lenz, C. Lancaster, J. Huisken, A. van Oudenaarden, and B. Steventon. 2018. ‘Neuromesodermal progenitors are a conserved source of spinal cord with divergent growth dynamics’, Development, 145.

Ayad, N. M. E., A. Almsoud, J. N. Lakins, A. Ghagre, A. J. Ehrlicher, O. D. Klein, F. Kai, and V. M. Weaver. 2026. ‘Tissue tension permits beta-catenin phosphorylation to drive mesoderm specification in human embryonic stem cells’, Dev Cell, 61: 1652–66 e7.

Azuara, V., P. Perry, S. Sauer, M. Spivakov, H. F. Jorgensen, R. M. John, M. Gouti, M. Casanova, G. Warnes, M. Merkenschlager, and A. G. Fisher. 2006. ‘Chromatin signatures of pluripotent cell lines’, Nat Cell Biol, 8: 532–8.

Baghdadi, M. B., R. M. Houtekamer, L. Perrin, A. Rao-Bhatia, M. Whelen, L. Decker, M. Bergert, C. Perez-Gonzalez, R. Bouras, G. Gropplero, A. K. H. Loe, A. Afkhami-Poostchi, X. Chen, X. Huang, S. Descroix, J. L. Wrana, A. Diz-Munoz, M. Gloerich, A. Ayyaz, D. Matic Vignjevic, and T. H. Kim. 2024. ‘PIEZO-dependent mechanosensing is essential for intestinal stem cell fate decision and maintenance’, Science, 386: eadj7615.

Banavar, S. P., E. K. Carn, P. Rowghanian, G. Stooke-Vaughan, S. Kim, and O. Campas. 2021. ‘Mechanical control of tissue shape and morphogenetic flows during vertebrate body axis elongation’, Sci Rep, 11: 8591.

Barriga, E. H., K. Franze, G. Charras, and R. Mayor. 2018. ‘Tissue stiffening coordinates morphogenesis by triggering collective cell migration in vivo’, Nature, 554: 523–27.

Beccari, L., N. Moris, M. Girgin, D. A. Turner, P. Baillie-Johnson, A. C. Cossy, M. P. Lutolf, D. Duboule, and A. M. Arias. 2018. ‘Multi-axial self-organization properties of mouse embryonic stem cells into gastruloids’, Nature, 562: 272–76.

Benazeraf, B., P. Francois, R. E. Baker, N. Denans, C. D. Little, and O. Pourquie. 2010. ‘A random cell motility gradient downstream of FGF controls elongation of an amniote embryo’, Nature, 466: 248–52.

Bergert, M., S. Lembo, S. Sharma, L. Russo, D. Milovanovic, K. H. Gretarsson, M. Bormel, P. A. Neveu, J. A. Hackett, E. Petsalaki, and A. Diz-Munoz. 2021. ‘Cell Surface Mechanics Gate Embryonic Stem Cell Differentiation’, Cell Stem Cell, 28: 209–16 e4.

Bernstein, B. E., T. S. Mikkelsen, X. Xie, M. Kamal, D. J. Huebert, J. Cuff, B. Fry, A. Meissner, M. Wernig, K. Plath, R. Jaenisch, A. Wagschal, R. Feil, S. L. Schreiber, and E. S. Lander. 2006. ‘A bivalent chromatin structure marks key developmental genes in embryonic stem cells’, Cell, 125: 315–26.

Biedzinski, S., G. Agsu, B. Vianay, M. Delord, L. Blanchoin, J. Larghero, L. Faivre, M. Thery, and S. Brunet. 2020. ‘Microtubules control nuclear shape and gene expression during early stages of hematopoietic differentiation’, EMBO J, 39: e103957.

Biedzinski, S., L. Faivre, B. Vianay, M. Delord, L. Blanchoin, J. Larghero, M. Théry, and S. Brunet. 2019. ‘Microtubules deform the nucleus and force chromatin reorganization during early differentiation of human hematopoietic stem cells’, bioRxiv: 763326.

Binagui-Casas, A., A. Granes, A. S. Ceccarelli, M. French, F. J. Wymeersch, R. Portero Migueles, J. Annoh, Y. Huang, E. P. Karagianni, F. C. K. Wong, R. Wright, A. S. Brumm, D. Lopez Ramajo, M. Takasato, S. Lowell, O. Chara, and V. Wilson. 2026. ‘Brachyury expression levels predict lineage potential and axis-forming ability of in vitro-derived neuromesodermal progenitors’, PLoS Biol, 24: e3003960.

Blassberg, R., H. Patel, T. Watson, M. Gouti, V. Metzis, M. J. Delas, and J. Briscoe. 2022. ‘Sox2 levels regulate the chromatin occupancy of WNT mediators in epiblast progenitors responsible for vertebrate body formation’, Nat Cell Biol, 24: 633–44.

Boylan, M., M. J. Anderson, D. M. Ornitz, and M. Lewandoski. 2020. ‘The Fgf8 subfamily (Fgf8, Fgf17 and Fgf18) is required for closure of the embryonic ventral body wall’, Development, 147.

Brown, J. M., and K. G. Storey. 2000. ‘A region of the vertebrate neural plate in which neighbouring cells can adopt neural or epidermal fates’, Curr Biol, 10: 869–72.

Brunet, T., A. Bouclet, P. Ahmadi, D. Mitrossilis, B. Driquez, A. C. Brunet, L. Henry, F. Serman, G. Béalle, C. Ménager, F. Dumas-Bouchiat, D. Givord, C. Yanicostas, D. Le-Roy, N. M. Dempsey, A. Plessis, and E. Farge. 2013. ‘Evolutionary conservation of early mesoderm specification by mechanotransduction in Bilateria’, Nature Communications, 4.

Bubna-Litic, M., G. Charras, and R. Mayor. 2025. ‘Tissue mechanics modulate morphogen signalling to induce the head organiser’, Cells Dev, 184: 203984.

Carley, E., R. M. Stewart, A. Zieman, I. Jalilian, D. E. King, A. Zubek, S. Lin, V. Horsley, and M. C. King. 2021. ‘The LINC complex transmits integrin-dependent tension to the nuclear lamina and represses epidermal differentiation’, Elife, 10.

Chen, C. S. 2008. ’Mechanotransduction - a field pulling together?’, J Cell Sci, 121: 3285–92.

Crisp, M., Q. Liu, K. Roux, J. B. Rattner, C. Shanahan, B. Burke, P. D. Stahl, and D. Hodzic. 2006. ’Coupling of the nucleus and cytoplasm: role of the LINC complex’, J Cell Biol, 172: 41–53.

Daga, Bijoy, Alice Yuen, Dillan Saunders, Tom W Hiscock, and Benjamin Steventon. 2026. ‘PCP-driven convergent flows break morphological symmetry in zebrafish embryonic explants’, bioRxiv: 2026.12.07.771974.

De Belly, H., A. Stubb, A. Yanagida, C. Labouesse, P. H. Jones, E. K. Paluch, and K. J. Chalut. 2021. ‘Membrane Tension Gates ERK-Mediated Regulation of Pluripotent Cell Fate’, Cell Stem Cell, 28: 273–84 e6.

Dejardin, T., P. S. Carollo, F. Sipieter, P. M. Davidson, C. Seiler, D. Cuvelier, B. Cadot, C. Sykes, E. R. Gomes, and N. Borghi. 2020. ‘Nesprins are mechanotransducers that discriminate epithelial-mesenchymal transition programs’, J Cell Biol, 219.

Edri, S., P. Hayward, P. Baillie-Johnson, B. J. Steventon, and A. Martinez Arias. 2019. ‘An epiblast stem cell-derived multipotent progenitor population for axial extension’, Development, 146.

Engler, A. J., S. Sen, H. L. Sweeney, and D. E. Discher. 2006. ‘Matrix elasticity directs stem cell lineage specification’, Cell, 126: 677–89.

Germain, P. L., A. Lun, C. Garcia Meixide, W. Macnair, and M. D. Robinson. 2021. ‘Doublet identification in single-cell sequencing data using scDblFinder’, F1000Res, 10: 979.

Ghazanfar, S., C. Guibentif, and J. C. Marioni. 2024. ‘Stabilized mosaic single-cell data integration using unshared features’, Nat Biotechnol, 42: 284–92.

Goelzer, M., A. Dudakovic, M. Olcum, B. Sen, E. Ozcivici, J. Rubin, A. J. van Wijnen, and G. Uzer. 2021. ‘Lamin A/C Is Dispensable to Mechanical Repression of Adipogenesis’, Int J Mol Sci, 22.

Gouti, M., A. Tsakiridis, F. J. Wymeersch, Y. Huang, J. Kleinjung, V. Wilson, and J. Briscoe. 2014. ‘In vitro generation of neuromesodermal progenitors reveals distinct roles for wnt signalling in the specification of spinal cord and paraxial mesoderm identity’, PLoS Biol, 12: e1001937.

Gritti, N., J. L. Lim, K. Anlas, M. Pandya, G. Aalderink, G. Martinez-Ara, and V. Trivedi. 2021. ‘MOrgAna: accessible quantitative analysis of organoids with machine learning’, Development, 148.

Gsell, Simon, Sham Tlili, Matthias Merkel, and Pierre-François Lenne. 2025. ‘Marangoni-like tissue flows enhance symmetry breaking of embryonic organoids’, Nature Physics, 21: 644–53.

Gudipaty, S. A., J. Lindblom, P. D. Loftus, M. J. Redd, K. Edes, C. F. Davey, V. Krishnegowda, and J. Rosenblatt. 2017. ‘Mechanical stretch triggers rapid epithelial cell division through Piezo1’, Nature, 543: 118–21.

Haghverdi, L., A. T. L. Lun, M. D. Morgan, and J. C. Marioni. 2018. ‘Batch effects in single-cell RNA-sequencing data are corrected by matching mutual nearest neighbors’, Nat Biotechnol, 36: 421–27.

Hamouda, M. S., C. Labouesse, and K. J. Chalut. 2020. ‘Nuclear mechanotransduction in stem cells’, Curr Opin Cell Biol, 64: 97–104.

Hamouda, Mehdi Seif, Celine Labouesse, George W. Wylde, Daniel Yamamoto, Yekaterina A. Miroshnikova, Srinjan Basu, Waterman M. Clare, and Kevin J. Chalut. 2025. ‘Intrinsic mechanotransduction during apical constriction licenses lineage competence in pluripotent stem cells’, bioRxiv: 2025.11.03.686286.

Hannezo, E., and C. P. Heisenberg. 2019. ‘Mechanochemical Feedback Loops in Development and Disease’, Cell, 178: 12–25.

Haque, F., D. J. Lloyd, D. T. Smallwood, C. L. Dent, C. M. Shanahan, A. M. Fry, R. C. Trembath, and S. Shackleton. 2006. ‘SUN1 interacts with nuclear lamin A and cytoplasmic nesprins to provide a physical connection between the nuclear lamina and the cytoskeleton’, Molecular and Cellular Biology, 26: 3738–51.

Harland, L. T. G., T. Lohoff, N. Koulena, N. Pierson, C. Pape, F. Ameen, J. Griffiths, B. Theeuwes, N. K. Wilson, A. Kreshuk, W. Reik, J. Nichols, L. Cai, J. C. Marioni, B. Gottgens, and S. Ghazanfar. 2025. ‘A spatiotemporal atlas of mouse gastrulation and early organogenesis to explore axial patterning and project in vitro models onto in vivo space’, Cell Rep, 44: 116047.

Hashmi, A., S. Tlili, P. Perrin, M. Lowndes, H. Peradziryi, J. M. Brickman, A. Martinez Arias, and P. F. Lenne. 2022. ‘Cell-state transitions and collective cell movement generate an endoderm-like region in gastruloids’, Elife, 11.

Henrique, D., E. Abranches, L. Verrier, and K. G. Storey. 2015. ‘Neuromesodermal progenitors and the making of the spinal cord’, Development, 142: 2864–75.

Hino, N., L. Rossetti, A. Marin-Llaurado, K. Aoki, X. Trepat, M. Matsuda, and T. Hirashima. 2020. ‘ERK-Mediated Mechanochemical Waves Direct Collective Cell Polarization’, Dev Cell, 53: 646–60 e8.

Hooper, Martin, Kate Hardy, Alan Handyside, Susan Hunter, and Marilyn Monk. 1987. ‘HPRT-deficient (Lesch–Nyhan) mouse embryos derived from germline colonization by cultured cells’, Nature, 326: 292–95.

Hubaud, A., and O. Pourquie. 2014. ‘Signalling dynamics in vertebrate segmentation’, Nat Rev Mol Cell Biol, 15: 709–21.

Ihalainen, T. O., L. Aires, F. A. Herzog, R. Schwartlander, J. Moeller, and V. Vogel. 2015. ‘Differential basal-to-apical accessibility of lamin A/C epitopes in the nuclear lamina regulated by changes in cytoskeletal tension’, Nat Mater, 14: 1252–61.

Isermann, P., and J. Lammerding. 2013. ‘Nuclear mechanics and mechanotransduction in health and disease’, Curr Biol, 23: R1113–21.

Iwashita, M., N. Kataoka, K. Toida, and Y. Kosodo. 2014. ‘Systematic profiling of spatiotemporal tissue and cellular stiffness in the developing brain’, Development, 141: 3793–8.

Jin, S., M. V. Plikus, and Q. Nie. 2025. ‘CellChat for systematic analysis of cell-cell communication from single-cell transcriptomics’, Nat Protoc, 20: 180–219.

Jo, K., Z. Y. Liu, G. Patel, Z. Yu, L. Yao, S. Teague, C. Johnson, J. Spence, and I. Heemskerk. 2026. ‘Endogenous FGFs drive ERK-dependent cell fate patterning in 2D human gastruloids’, Development, 153.

Kassianidou, E., J. Kalita, and R. Y. H. Lim. 2019. ‘The role of nucleocytoplasmic transport in mechanotransduction’, Exp Cell Res, 377: 86–93.

Kingston, Alex J., Annabelle A. M. Wurmser, Aditi S. Kulkarni, Kejia Miao, Gökçe G. Agsu, András Lakatos, and Srinjan Basu. 2026. ‘Organoids reveal niche-specific mechanotransduction-guided human cortical patterning and cell fate acquisition’, bioRxiv: 2026.07.15.736390.

Kokity, L., Z. Czimmerer, B. Benyhe-Kis, A. Poscher, E. Belai, G. Steinbach, Z. Lipinszki, and M. K. Pirity. 2024. ‘Brachyury co-operates with polycomb protein RYBP to regulate gastrulation and axial elongation in vitro’, Front Cell Dev Biol, 12: 1498346.

Le, H. Q., S. Ghatak, C. Y. Yeung, F. Tellkamp, C. Gunschmann, C. Dieterich, A. Yeroslaviz, B. Habermann, A. Pombo, C. M. Niessen, and S. A. Wickstrom. 2016. ‘Mechanical regulation of transcription controls Polycomb-mediated gene silencing during lineage commitment’, Nat Cell Biol, 18: 864–75.

Lee, Ming-Kang, Sebastian D. Mackowiak, Daniel Felismino, Jeron Venhuizen, Maria Walther, and Alexander Meissner. 2026. ‘Temporal degradation of PRC2 uncovers specific developmental dependencies’, bioRxiv: 2026.04.18.719361.

Li, L., H. Liu, P. Dong, D. Li, W. R. Legant, J. B. Grimm, L. D. Lavis, E. Betzig, R. Tjian, and Z. Liu. 2016. ‘Real-time imaging of Huntingtin aggregates diverting target search and gene transcription’, Elife, 5.

Lomakin, A. J., C. J. Cattin, D. Cuvelier, Z. Alraies, M. Molina, G. P. F. Nader, N. Srivastava, P. J. Saez, J. M. Garcia-Arcos, I. Y. Zhitnyak, A. Bhargava, M. K. Driscoll, E. S. Welf, R. Fiolka, R. J. Petrie, N. S. De Silva, J. M. Gonzalez-Granado, N. Manel, A. M. Lennon-Dumenil, D. J. Muller, and M. Piel. 2020. ‘The nucleus acts as a ruler tailoring cell responses to spatial constraints’, Science, 370.

Lombardi, M. L., D. E. Jaalouk, C. M. Shanahan, B. Burke, K. J. Roux, and J. Lammerding. 2011. ‘The interaction between nesprins and sun proteins at the nuclear envelope is critical for force transmission between the nucleus and cytoskeleton’, J Biol Chem, 286: 26743–53.

Luxton, G. W. G., E. R. Gomes, E. S. Folker, E. Vintinner, and G. G. Gundersen. 2010. ‘Linear Arrays of Nuclear Envelope Proteins Harness Retrograde Actin Flow for Nuclear Movement’, Science, 329: 956–59.

Maniotis, A. J., C. S. Chen, D. E. Ingber, and Author New Collective. 1997. ‘Demonstration of mechanical connections between integrins, cytoskeletal filaments, and nucleoplasm that stabilize nuclear structure’, Proc Natl Acad Sci U S A, 94: 849–54.

McCreery, K. P., A. Stubb, R. Stephens, N. A. Fursova, A. Cook, K. Kruse, A. Michelbach, L. C. Biggs, A. Keikhosravi, S. Nykanen, R. Pulkkanen, C. Hyden-Granskog, J. Zou, J. W. Lackmann, C. M. Niessen, S. Vuoristo, Y. A. Miroshnikova, and S. A. Wickstrom. 2025. ‘Mechano-osmotic signals control chromatin state and fate transitions in pluripotent stem cells’, Nat Cell Biol, 27: 1757–70.

McNamara, H. M., S. C. Solley, B. Adamson, M. M. Chan, and J. E. Toettcher. 2024. ‘Recording morphogen signals reveals mechanisms underlying gastruloid symmetry breaking’, Nat Cell Biol, 26: 1832–44.

Merle, T., M. Cazales, T. Mangeat, R. Bouzignac, A. Proag, B. Ronsin, C. Rouviere, E. Pitot, and M. Suzanne. 2025. ‘Compressive stress drives morphogenetic apoptosis through lateral tension and Piezo’, Cell Rep, 44: 116161.

Metzis, V., S. Steinhauser, E. Pakanavicius, M. Gouti, D. Stamataki, K. Ivanovitch, T. Watson, T. Rayon, S. N. Mousavy Gharavy, R. Lovell-Badge, N. M. Luscombe, and J. Briscoe. 2018. ‘Nervous System Regionalization Entails Axial Allocation before Neural Differentiation’, Cell, 175: 1105–18 e17.

Mierke, C. T. 2026. ‘Nuclear Mechanics and Nuclear Mechanotransduction in Cancer Cell Migration and Invasion’, Biomolecules, 16.

Mongera, A., P. Rowghanian, H. J. Gustafson, E. Shelton, D. A. Kealhofer, E. K. Carn, F. Serwane, A. A. Lucio, J. Giammona, and O. Campas. 2018. ‘A fluid-to-solid jamming transition underlies vertebrate body axis elongation’, Nature, 561: 401–05.

Moos, F., S. Suppinger, G. de Medeiros, K. C. Oost, A. Boni, C. Remy, S. L. Weevers, C. Tsiairis, P. Strnad, and P. Liberali. 2024. ‘Open-top multisample dual-view light-sheet microscope for live imaging of large multicellular systems’, Nat Methods, 21: 798–803.

Moris, N., K. Anlas, S. C. van den Brink, A. Alemany, J. Schroder, S. Ghimire, T. Balayo, A. van Oudenaarden, and A. Martinez Arias. 2020. ‘An in vitro model of early anteroposterior organization during human development’, Nature, 582: 410–15.

Mui, B. W. H., J. J. Y. Wong, C. E. Dumas, J. H. Wang, T. Bray, K. Hirose, L. Connolly, A. Winkel, S. Timmler, N. A. Bright, E. Sliauteryte, R. T. Karadottir, P. G. Robey, K. Franze, K. J. Chalut, and M. A. Storer. 2026. ‘Hyaluronic acid and tissue mechanics orchestrate mammalian digit tip regeneration’, Science, 392: eady3136.

Naganathan, S. R., M. Popovic, and A. C. Oates. 2022. ‘Left-right symmetry of zebrafish embryos requires somite surface tension’, Nature, 605: 516–21.

Nava, M. M., Y. A. Miroshnikova, L. C. Biggs, D. B. Whitefield, F. Metge, J. Boucas, H. Vihinen, E. Jokitalo, X. Li, J. M. Garcia Arcos, B. Hoffmann, R. Merkel, C. M. Niessen, K. N. Dahl, and S. A. Wickstrom. 2020. ‘Heterochromatin-Driven Nuclear Softening Protects the Genome against Mechanical Stress-Induced Damage’, Cell, 181: 800–17 e22.

Niethammer, P. 2021. ‘Components and Mechanisms of Nuclear Mechanotransduction’, Annu Rev Cell Dev Biol, 37: 233–56.

Pachitariu, M., and C. Stringer. 2022. ‘Cellpose 2.0: how to train your own model’, Nat Methods, 19: 1634–41.

Padmakumar, V. C., T. Libotte, W. S. Lu, H. Zaim, S. Abraham’, A. A. Noegel, J. Gotzmann, R. Foisner, and L. Karakesisoglou. 2005. ’The inner nuclear membrane protein Sun1 mediates the anchorage of Nesprin-2 to the nuclear envelope’, Journal of Cell Science, 118: 3419–30.

Pereyra, M., A. Drusko, F. Kramer, F. Strobl, E. H. K. Stelzer, and F. Matthaus. 2021. ‘QuickPIV: Efficient 3D particle image velocimetry software applied to quantifying cellular migration during embryogenesis’, BMC Bioinformatics, 22: 579.

Pijuan-Sala, B., J. A. Griffiths, C. Guibentif, T. W. Hiscock, W. Jawaid, F. J. Calero-Nieto, C. Mulas, X. Ibarra-Soria, R. C. V. Tyser, D. L. L. Ho, W. Reik, S. Srinivas, B. D. Simons, J. Nichols, J. C. Marioni, and B. Gottgens. 2019. ‘A single-cell molecular map of mouse gastrulation and early organogenesis’, Nature, 566: 490–95.

Punovuori, K., R. P. Migueles, M. Malaguti, G. Blin, K. G. Macleod, N. O. Carragher, T. Pieters, F. van Roy, M. P. Stemmler, and S. Lowell. 2019. ‘N-cadherin stabilises neural identity by dampening anti-neural signals’, Development, 146.

Raffaelli, Ana, Tom P.J. Wyatt, Claire S. Simon, Léa M.D. Wenger, Kathy K. Niakan, Ewa K. Paluch, and Kevin J. Chalut. 2026. ‘Basement membrane mechanics drives patterned response to developmental signalling’, bioRxiv: 2026.02.13.705301.

Rauzi, M., U. Krzic, T. E. Saunders, M. Krajnc, P. Ziherl, L. Hufnagel, and M. Leptin. 2015. ‘Embryo-scale tissue mechanics during Drosophila gastrulation movements’, Nat Commun, 6: 8677.

Rosenberg, A. B., C. M. Roco, R. A. Muscat, A. Kuchina, P. Sample, Z. Yao, L. T. Graybuck, D. J. Peeler, S. Mukherjee, W. Chen, S. H. Pun, D. L. Sellers, B. Tasic, and G. Seelig. 2018. ‘Single-cell profiling of the developing mouse brain and spinal cord with split-pool barcoding’, Science, 360: 176–82.

Sambasivan, R., and B. Steventon. 2020. ‘Neuromesodermal Progenitors: A Basis for Robust Axial Patterning in Development and Evolution’, Front Cell Dev Biol, 8: 607516.

Segel, M., B. Neumann, M. F. E. Hill, I. P. Weber, C. Viscomi, C. Zhao, A. Young, C. C. Agley, A. J. Thompson, G. A. Gonzalez, A. Sharma, S. Holmqvist, D. H. Rowitch, K. Franze, R. J. M. Franklin, and K. J. Chalut. 2019. ‘Niche stiffness underlies the ageing of central nervous system progenitor cells’, Nature, 573: 130–34.

Serrano Nájera, Guillermo, Apolline Delahaye, and Benjamin J. Steventon. 2026. ‘Gastruloids reveal alternative morphogenetic routes for body axis elongation with distinct cytoskeletal dependencies’, bioRxiv: 2025.08.04.668470.

Shellard, A., and R. Mayor. 2021. ‘Collective durotaxis along a self-generated stiffness gradient in vivo’, Nature, 600: 690–94.

Stephens, A. D., E. J. Banigan, S. A. Adam, R. D. Goldman, and J. F. Marko. 2017. ‘Chromatin and lamin A determine two different mechanical response regimes of the cell nucleus’, Mol Biol Cell, 28: 1984–96.

Szklarczyk, D., K. Nastou, M. Koutrouli, R. Kirsch, F. Mehryary, R. Hachilif, D. Hu, M. E. Peluso, Q. Huang, T. Fang, N. T. Doncheva, S. Pyysalo, P. Bork, L. J. Jensen, and C. von Mering. 2025. ‘The STRING database in 2025: protein networks with directionality of regulation’, Nucleic Acids Res, 53: D730–D37.

Tajik, A., Y. Zhang, F. Wei, J. Sun, Q. Jia, W. Zhou, R. Singh, N. Khanna, A. S. Belmont, and N. Wang. 2016. ‘Transcription upregulation via force-induced direct stretching of chromatin’, Nat Mater, 15: 1287–96.

Talwar, S., A. Kumar, M. Rao, G. I. Menon, and G. V. Shivashankar. 2013. ‘Correlated spatio-temporal fluctuations in chromatin compaction states characterize stem cells’, Biophys J, 104: 553–64.

Thielicke, William, and René Sonntag. 2021. ‘Particle Image Velocimetry for MATLAB: Accuracy and enhanced algorithms in PIVlab’, Journal of Open Research Software.

Thompson, A. J., E. K. Pillai, I. B. Dimov, S. K. Foster, C. E. Holt, and K. Franze. 2019. ‘Rapid changes in tissue mechanics regulate cell behaviour in the developing embryonic brain’, Elife, 8.

Thomson, L., L. Muresan, and B. Steventon. 2021. ‘The zebrafish presomitic mesoderm elongates through compaction-extension’, Cells Dev, 168: 203748.

Trani-Bustos, Marc, Ryan G Savill, Arthur Boutillon, Petr Pospíšil, Deniz Conkar, Claudia Froeb, Johannes R Soltwedel, Heidi L van de Wouw, Ellen M Sletten, Jesse V Veenvliet, and Otger Campàs. 2025. ‘Tissue surface mechanics constrains proliferation-driven forces to guide mammalian body axis elongation’, bioRxiv: 2025.10.27.684710.

Trapnell, C., D. Cacchiarelli, J. Grimsby, P. Pokharel, S. Li, M. Morse, N. J. Lennon, K. J. Livak, T. S. Mikkelsen, and J. L. Rinn. 2014. ‘The dynamics and regulators of cell fate decisions are revealed by pseudotemporal ordering of single cells’, Nat Biotechnol, 32: 381–86.

Turner, D. A., P. C. Hayward, P. Baillie-Johnson, P. Rue, R. Broome, F. Faunes, and A. Martinez Arias. 2014. ‘Wnt/beta-catenin and FGF signalling direct the specification and maintenance of a neuromesodermal axial progenitor in ensembles of mouse embryonic stem cells’, Development, 141: 4243–53.

Tzouanacou, E., A. Wegener, F. J. Wymeersch, V. Wilson, and J. F. Nicolas. 2009. ‘Redefining the progression of lineage segregations during mammalian embryogenesis by clonal analysis’, Dev Cell, 17: 365–76.

Uzer, G., G. Bas, B. Sen, Z. Xie, S. Birks, M. Olcum, C. McGrath, M. Styner, and J. Rubin. 2018. ‘Sun-mediated mechanical LINC between nucleus and cytoskeleton regulates betacatenin nuclear access’, J Biomech, 74: 32–40.

Uzer, G., C. T. Rubin, and J. Rubin. 2016. ‘Cell Mechanosensitivity is Enabled by the LINC Nuclear Complex’, Curr Mol Biol Rep, 2: 36–47.

Van den Berge, K., H. Roux de Bezieux, K. Street, W. Saelens, R. Cannoodt, Y. Saeys, S. Dudoit, and L. Clement. 2020. ‘Trajectory-based differential expression analysis for single-cell sequencing data’, Nat Commun, 11: 1201.

van den Brink, S. C., A. Alemany, V. van Batenburg, N. Moris, M. Blotenburg, J. Vivie, P. Baillie-Johnson, J. Nichols, K. F. Sonnen, A. Martinez Arias, and A. van Oudenaarden. 2020. ‘Single-cell and spatial transcriptomics reveal somitogenesis in gastruloids’, Nature, 582: 405–09.

van den Brink, S. C., P. Baillie-Johnson, T. Balayo, A. K. Hadjantonakis, S. Nowotschin, D. A. Turner, and A. Martinez Arias. 2014. ‘Symmetry breaking, germ layer specification and axial organisation in aggregates of mouse embryonic stem cells’, Development, 141: 4231–42.

Veenvliet, J. V., A. Bolondi, H. Kretzmer, L. Haut, M. Scholze-Wittler, D. Schifferl, F. Koch, L. Guignard, A. S. Kumar, M. Pustet, S. Heimann, R. Buschow, L. Wittler, B. Timmermann, A. Meissner, and B. G. Herrmann. 2020. ‘Mouse embryonic stem cells self-organize into trunk-like structures with neural tube and somites’, Science, 370.

Venturini, V., F. Pezzano, F. Catala Castro, H. M. Hakkinen, S. Jimenez-Delgado, M. Colomer-Rosell, M. Marro, Q. Tolosa-Ramon, S. Paz-Lopez, M. A. Valverde, J. Weghuber, P. Loza-Alvarez, M. Krieg, S. Wieser, and V. Ruprecht. 2020. ‘The nucleus measures shape changes for cellular proprioception to control dynamic cell behavior’, Science, 370.

Voigt, P., W. W. Tee, and D. Reinberg. 2013. ‘A double take on bivalent promoters’, Genes Dev, 27: 1318–38.

Wang, W., C. Lin, D. Lu, Z. Ning, T. Cox, D. Melvin, X. Wang, A. Bradley, and P. Liu. 2008. ‘Chromosomal transposition of PiggyBac in mouse embryonic stem cells’, Proc Natl Acad Sci U S A, 105: 9290–5.

Wurmser, Annabelle A.M., Lingjun Mao, Nina Markevych, Gökçe G. Agsu, Yuze Cao, Ziwei Zhang, Mantas Jonaitis, Natasha De Winter, Benjamin D. Simons, Madapura M. Pradeepa, David Holcman, Thorsten E. Boroviak, David Klenerman, Shamith Samarajiwa, and Srinjan Basu. 2026. ‘WNT/β-catenin increases 3D chromatin mobility and reorganisation during posterior cell state transitions’, bioRxiv: 2026.10.05.756771.

Xiong, F., W. Ma, B. Benazeraf, L. Mahadevan, and O. Pourquie. 2020. ‘Mechanical Coupling Coordinates the Co-elongation of Axial and Paraxial Tissues in Avian Embryos’, Dev Cell, 55: 354–66 e5.

Zhang, Q., R. M. Minaisah, E. Ferraro, C. Li, L. J. Porter, C. Zhou, F. Gao, J. Zhang, D. Rajgor, F. Autore, C. M. Shanahan, and D. T. Warren. 2016. ‘N-terminal nesprin-2 variants regulate beta-catenin signalling’, Exp Cell Res, 345: 168–79.

